# Negative control genes calibrate differential expression of microglia in Alzheimer’s disease

**DOI:** 10.64898/2026.11.27.769772

**Authors:** Rita Li, Katherine E. Prater, Kevin Z. Lin

## Abstract

Microglia are central to the genetics of Alzheimer’s disease (AD), yet the differentially expressed genes (DEGs) reported by single-nucleus RNA sequencing studies rarely recur across cohorts. Across eight studies of the human prefrontal cortex, over 4,600 genes were nominated as AD microglial DEGs, but only 34% appeared in two or more studies. While these studies used varying analytical pipelines, we show that even applying a single unified workflow across four AD datasets results in inflated false discoveries when case-control statuses are randomly permuted. To overcome this dataset-to-dataset variability, we developed a two-part framework that first identifies disease-invariant negative control genes and then uses them as an internal baseline to calibrate differential expression. Using equivalence testing (two one-sided tests, TOST) across multiple datasets, we nominated 275 human microglia negative control (HuMiNC) genes whose expression remains statistically unchanged between AD and control donors. These HuMiNC genes are robustly expressed across microglial states, remain stable with age, and govern core cellular processes rather than AD-associated immune pathways. Next, our calibration method, CaDENCe (calibrated differential expression with negative controls), removes unwanted donor-level variation captured by the HuMiNC genes and requires candidate DEGs to exceed the baseline variation observed among these controls. When case-control statuses were permuted, CaDENCe eliminated false-discovery inflation, reporting at most one DEG in over 90% of permutations. On the observed data, CaDENCe identified 6 to 49 DEGs per datasets, including 18 genes replicated in the same direction across at least two datasets – most notably *PTPRG*, which was upregulated in all four. Furthermore, in seven independent validation datasets, DEGs identified by CaDENCe replicated in the same direction more than three times as often as those from standard pseudobulk analysis alone (34% vs. 10%). Ultimately, cell-type- and disease-specific negative controls provide a universal reference standard that harmonizes differential expression across heterogeneous human cohorts.

## 1 Introduction

Alzheimer’s disease (AD), the most common cause of dementia, is defined neuropathologically by extracellular amyloid-*β* plaques and intracellular tangles of hyperphosphorylated tau. Microglia, the resident immune cells of the brain, surround these plaques and carry out the phagocytosis, synaptic pruning, and lipid handling that change as the disease progresses. Human genetics also points to microglia, as the genes near the 75 AD risk loci of a genome-wide association study of over 111,000 cases were enriched in the expression of microglia and of no other brain cell type^1^. Because risk genes such as *APOE*, *TREM2*, *BIN1*, and *PLCG2* are expressed in microglia, the genes whose microglial expression changes in AD are a common starting point for mechanistic experiments and for the choice of therapeutic targets.

Single-nucleus RNA sequencing (snRNA-seq) of post-mortem human brain across dozens to hundreds of donors has been used to nominate differentially expressed (DE) genes associated with AD pathology^2–6^. These datasets measure the gene expression in individual microglia, and test for differentially expressed genes (DEGs) based on either pseudobulk profiles aggregating each donor’s microglia (DESeq2^7^ and dreamlet^8^) or cell-level mixed models (NEBULA^9^). However, the DEGs reported by independent studies overlap little, even among studies of the same brain region: of the 4,639 genes reported by eight studies of the prefrontal cortex, only 34% were reported by two or more (Fig. 1b). Part of this disagreement could originate from the differences in the donors, as cohorts differ in genetic ancestry, education, and recruitment protocol^10–12^. Another part could originate from the DE test itself: Murphy et al.^13^ reanalyzed the first snRNA-seq study of AD^2^ with donor-level pseudobulk counts, which reduced the DEGs across its six cell types from 14,274 to 26 at the same false discovery rate, because testing each nucleus as an independent replicate understates the variation between donors^14^. This disagreement of DEGs could obstruct therapeutic developments for treating AD, since it is unclear if a genetic target for a drug is unique to a particular population of people or universally applicable across the entire population.

**Fig. 1.**
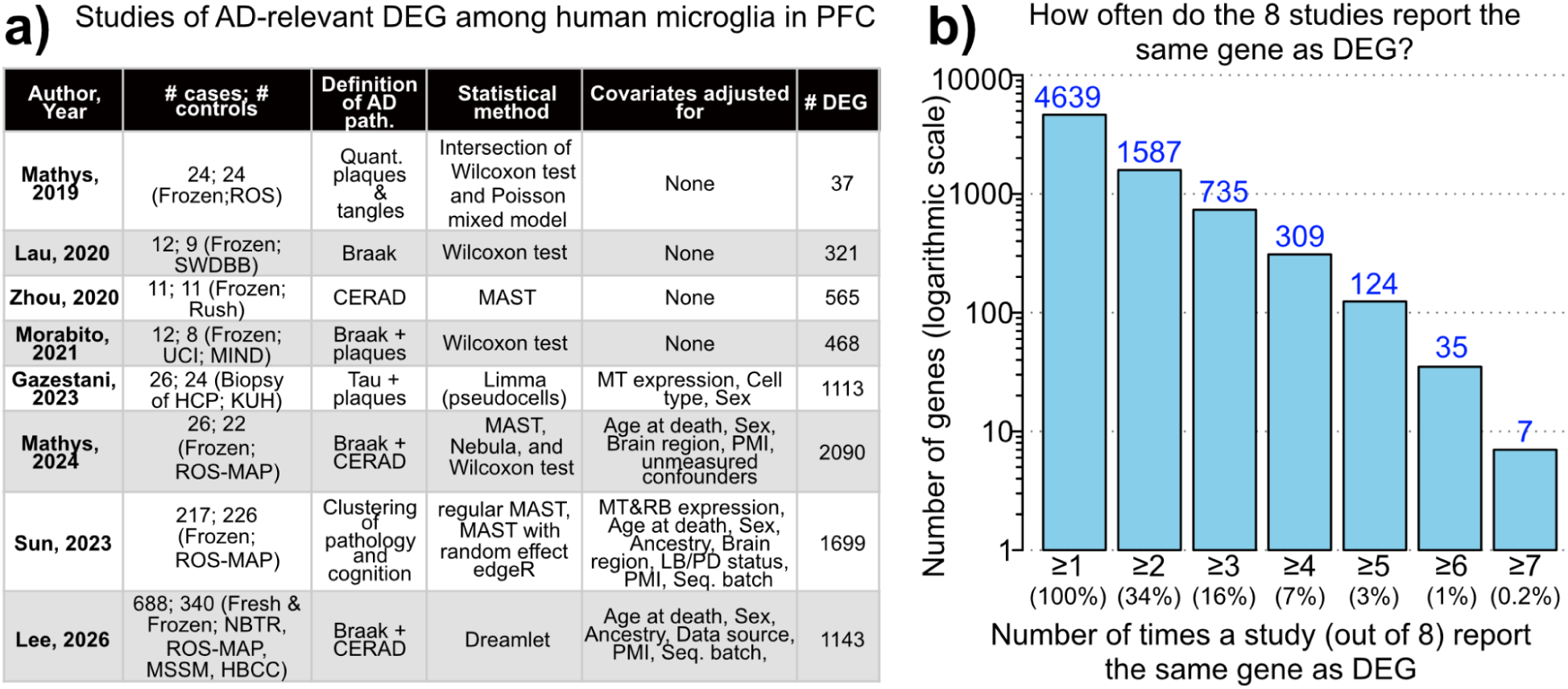
Microglial DEGs reported by eight snRNA-seq studies of AD prefrontal cortex overlap little. **a)** The eight studies^2,3,22–27^, with the numbers of AD cases and controls (tissue type and source in parentheses), the neuropathological definition of AD, the DE method, the covariates adjusted for, and the number of microglial DEGs reported. **b)** Number of genes, on a logarithmic scale, that at least the given number of studies reported as a DEG. The count is printed above each bar, and the percentage below each bar is the share of the 4,639 genes reported at least once. DEG, differentially expressed gene; PFC, prefrontal cortex; MT, mitochondrial; RB, ribosomal; PMI, post-mortem interval; LB/PD, Lewy body or Parkinson’s disease. ROS, Religious Orders Study; ROS-MAP, Religious Orders Study and Rush Memory and Aging Project; Rush, Rush Alzheimer’s Disease Center; SWDBB, South West Dementia Brain Bank; UCI MIND, University of California, Irvine Institute for Memory Impairments and Neurological Disorders; NBTR, NIH Brain and Tissue Repository; MSSM, Mount Sinai NIH Brain Bank and Tissue Repository; HBCC, NIMH Human Brain Collection Core; KUH, Kuopio University Hospital; HCP, patients evaluated for hydrocephalus.

Motivated by this gap, we investigate the possibility of defining the concept of *negative control genes*, which could serve as an internal baseline to calibrate differential expression. As an analogy, at the bench, a change in gene expression is judged against a reference measured in the same sample, such as a reference gene in quantitative PCR, since its level is assumed to be unaffected by the condition under study. The statistical counterpart for genome-wide data would be our negative control genes, whose expression does not change with the phenotype of interest and whose test statistics therefore show how an unchanged gene behaves in a given dataset^15,16^. Housekeeping genes are the usual choice of negative controls^17–19^, but the published housekeeping lists were compiled across many tissues and cell types without specificity to microglia or to AD, so a gene on such a list may be weakly expressed in microglia or may itself change in AD. To our knowledge, no set of negative controls has been defined for microglia in AD.

We nominate our negative control genes from several snRNA-seq datasets and then use them to calibrate DE. Because AD pathology disrupts many aspects of microglial biology, a sufficiently large dataset is likely to detect a small shift in the expression of many genes. Therefore, we call a gene a negative control when its expression differs between AD and control donors by less than a pre-specified margin. Specifically, we apply the two one-sided tests (TOST) procedure to the log fold-change and standard error that a DE method reports for each gene, and we require that a negative control be equivalent in more than one dataset, well expressed in microglia, and absent from published DEG lists. In each dataset, the negative controls then supply the unwanted variation shared among donors and an empirical null distribution against which the remaining genes are tested, following ideas from previous statistical workflows^15,16,20,21^.

We first show that a standard pseudobulk analysis with DESeq2 is not calibrated in four snRNA-seq datasets of AD microglia, as it called at least one DEG in 28% to 65% of permutations of the case-control status, in which no gene is truly differentially expressed. We then nominate 275 negative controls from these four datasets, which we name **HuMiNC** (human microglia negative controls), and show that they are genes of core cellular processes, such as transcription, protein turnover, and intracellular transport, that are expressed across microglial states and stable with age. Our calibration, **CaDENCe** (calibrated differential expression with negative controls), tests every other gene of a dataset against a null distribution fitted to the HuMiNC genes of the same dataset. CaDENCe improves the analysis in two settings: with the case-control status permuted, it called at most one DEG in 91% to 98% of permutations, and with the observed status, its DEGs were found again with the same direction in seven additional datasets more often than those of DESeq2 alone (34% against 10%), a property we refer to as *replicability*. CaDENCe called 6 to 49 DEGs per dataset, of which 18 were called with the same direction in at least two datasets, including *PTPRG* in all four and *MYO1E* and *TPRG1* in three, and several of the 18 mark the lipid-associated and disease-associated microglial states described by earlier studies. Because the nomination requires only a log fold-change and a standard error per gene from several datasets, the same procedure extends to other cell types and to other neurodegenerative diseases whose donors are similarly heterogeneous.

## 2 Results

### 2.1 Microglial DEGs reported by various studies overlap little

To motivate the need for negative controls, we first sought to measure how well published microglial DEGs agree. To do this, we aggregated the microglial DE results of eight snRNA-seq studies of human AD prefrontal cortex^2,3,22–27^ and counted, for each gene, the number of studies that reported it as a DEG at an adjusted p-value below 0.05 (Fig. 1a; Methods). Across the eight studies, 4,639 genes were reported as DEGs at least once. Only 1,587 of these genes (34%) were reported by two or more studies. However, a handful of genes such as *DPYD* and *SPP1* were reported by seven of the eight studies, and *PTPRG* was reported by six (Fig. 1b). Because a DEG reported by one study is the usual starting point for follow-up experiments and for choosing therapeutic targets, this low overlap leaves most published microglial DEGs without independent support. Although differences in dataset composition, tissue handling, and analysis pipeline lower the agreement between any two studies, we expected more of the reported genes to recur across studies of the same cell type in the same brain region. The disagreement extends to the direction of the reported changes: among the genes that either study of a pair reported as a DEG and for which both published an effect size, the two log fold-changes had the same sign for a median of 57% of genes across the 28 pairs of studies (range 27% to 76%), against 50% expected by chance (Supplementary Fig. S1). The eight studies also differ in their DE method, which ranges from a Wilcoxon test on individual nuclei to mixed models and pseudobulk analyses, and in the covariates they adjust for (Fig. 1a), so part of the disagreement can originate in the analysis and not in the tissue.

### 2.2 Permutations demonstrate miscalibration in differential expression testing natively, illustrating a potential need for negative controls

To test whether one uniform DE workflow can mitigate this disagreement, we reanalyzed four primary snRNA-seq datasets of AD microglia from the prefrontal cortex that differ in how the microglia were obtained, in sequencing depth, and in the number of donors. Supplementary Table S1 lists, for each of the four datasets, the number of donors, the number of microglial nuclei, the sequencing depth, and the microglial states that the authors annotated. Prater^4^ enriched microglia by sorting nuclei for the transcription factor PU.1, which yields several thousand microglia for each of its 22 donors. Gabitto (SEA-AD)^6^ has 80 donors and the highest sequencing depth of the four datasets, with a median of 3,142 unique molecular identifiers per nucleus over the tested genes, against 1,399 to 1,976 in the other three (Supplementary Table S1). Sun^3^ and Green^5^, with 340 and 428 donors, both come from the Religious Orders Study and the Rush Memory and Aging Project (ROSMAP), so they share a study design while differing in how the libraries were prepared and processed. Sun, published a year before Green, prepared one library per donor with an earlier version of the alignment software and reports no correction for ambient RNA, whereas Green pooled the nuclei of eight donors per library, assigned each nucleus to its donor by genotype, and removed ambient RNA computationally. Together, the four datasets form a coherent test bed, and we refer to them as Prater, Gabitto, Sun, and Green in the remainder of the paper.

From a statistical perspective, we hypothesized that the low overlap reflects not only biological differences between datasets but also miscalibration of the DE tests. This would mean that the test statistics of unchanged genes do not follow the null distribution that the method assumes. Covariates such as age at death and sex can affect expression in ways that the negative binomial model of DESeq2 does not fully capture. Because these unmodeled factors are shared across genes, any assignment of AD and control status that happens to correlate with them shifts or widens the z-scores of many genes together, which inflates the number of DEGs. Earlier benchmarks found that pseudobulk methods report almost no DEGs after the case-control status is permuted^13,14^. To test whether DESeq2 is also calibrated on microglial pseudobulk data from human AD datasets, whose donors differ in these covariates, we permuted the case-control status across donors within each dataset, keeping each donor’s nuclei and covariates together, and repeated the DE analysis for 100 permutations per dataset (Methods). Because random permutation breaks any association between the case-control status and expression while keeping the correlation among genes, every gene is null in the permuted data, so a calibrated test reports almost no DEGs after multiple-testing correction.

DESeq2 called up to 230 DEGs in a single permutation after multiple-testing correction, with the number varying widely across permutations and datasets (Fig. 2a). Because every DEG in permuted data is a false discovery, a calibrated test followed by the Benjamini-Hochberg procedure at a false discovery rate of 0.05 calls at least one DEG in at most 5% of permutations (Methods). DESeq2 called at least one DEG in 65% of the permutations of Prater, 28% for Gabitto, 41% for Sun, and 39% for Green (Fig. 2a). Fig. 2b shows one permutation per dataset that produced many DEGs: 230 in Prater, 27 in Gabitto, 7 in Sun, and 112 in Green. The permuted AD status of these four permutations had a Jaccard index of 0.33 to 0.47 with the observed case-control status, close to the similarity expected of a random permutation of the status in each dataset (0.37 to 0.50). This means that the DEGs called in these permutations are unlikely to capture true biological changes associated with AD.

**Fig. 2.**
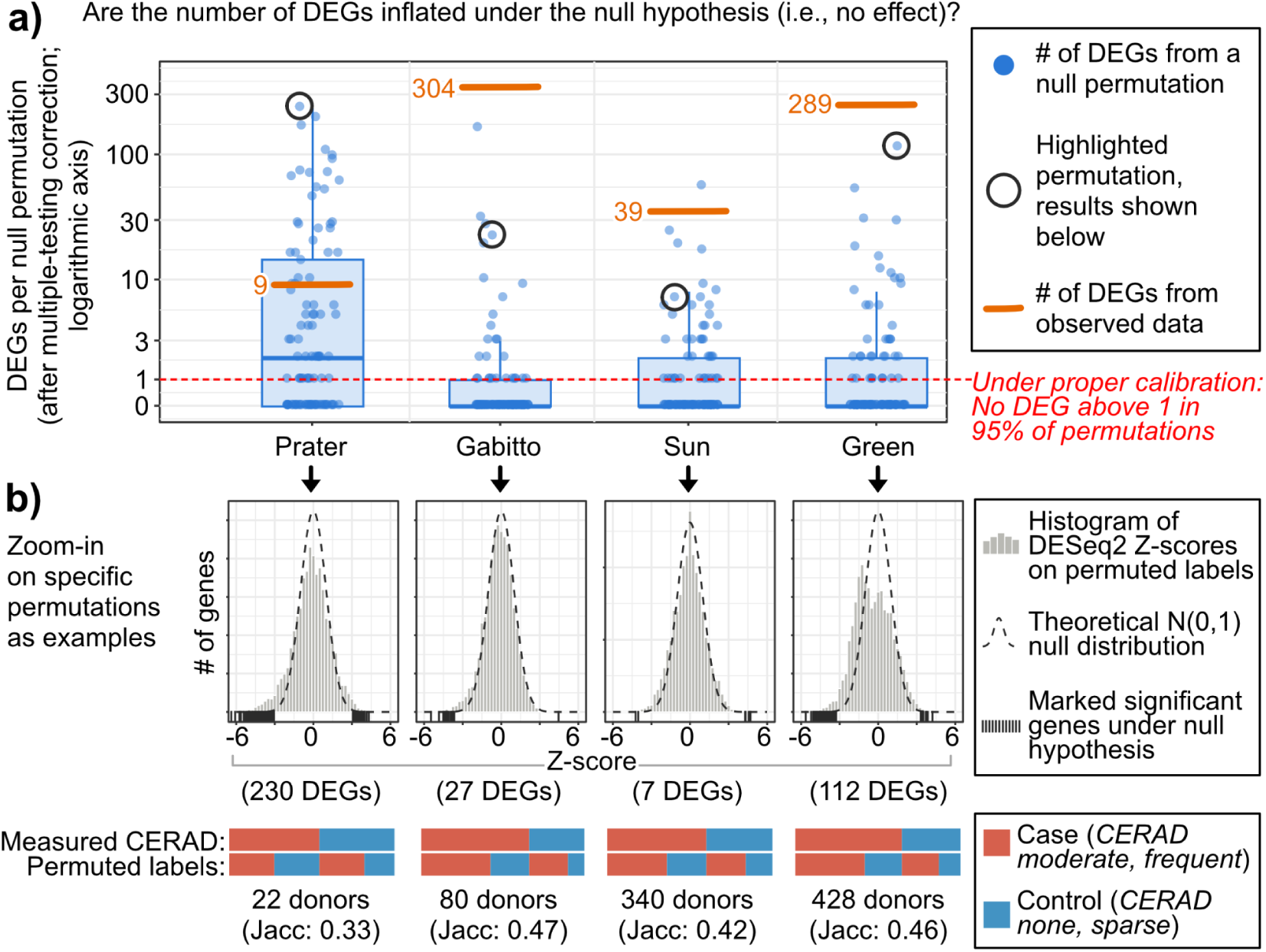
DESeq2 calls DEGs after the case-control status is permuted. **a)** Number of DEGs across 100 permutations of the case-control status. Each blue point is one permutation, and each box spans the quartiles of a dataset with the median as a line. The orange segment and number give the DEGs under the observed status. The red dashed line at one DEG is the reference, and black circles mark the permutation shown in **b**. **b)** For the circled permutation, the histogram of the DESeq2 z-scores of all genes, with the standard normal density as a dashed curve and a black tick below the axis for each DEG, whose number is given in parentheses. The two strips below each histogram show the donors of the dataset ordered by their observed status (top; CERAD) and the permuted status of each donor (bottom), with AD donors in red and control donors in blue. The Jaccard index (Jacc) between the observed and permuted statuses is shown in parentheses.

### 2.3 Equivalence testing across datasets nominates 275 negative control genes

We define a *negative control* as a gene whose expression is unaffected by the progression of AD, and we use a set of such genes to calibrate the DE results of different datasets. Because a gene is a negative control only with respect to one biological contrast^15^, we nominate the controls from snRNA-seq datasets of microglia from AD and control donors, using three criteria (Fig. 3b). First, none of the eight published studies of Fig. 1 reported the gene as a microglial DEG. Second, the gene is detected in at least 5% of microglia in all four datasets (Fig. 3a). Third, the gene has statistical evidence of equivalent expression between AD and control donors, because a gene can meet the first two criteria when no study had the power to detect its change. This evidence comes from TOST^28,29^, which declares a gene equivalent when the confidence interval of its DESeq2 log fold-change lies inside a margin ±*δ*, where we set *δ* = 0.1 on the natural-log scale to treat a change in expression of less than about 10% as negligible (Methods; Supplementary Fig. S3).

**Fig. 3.**
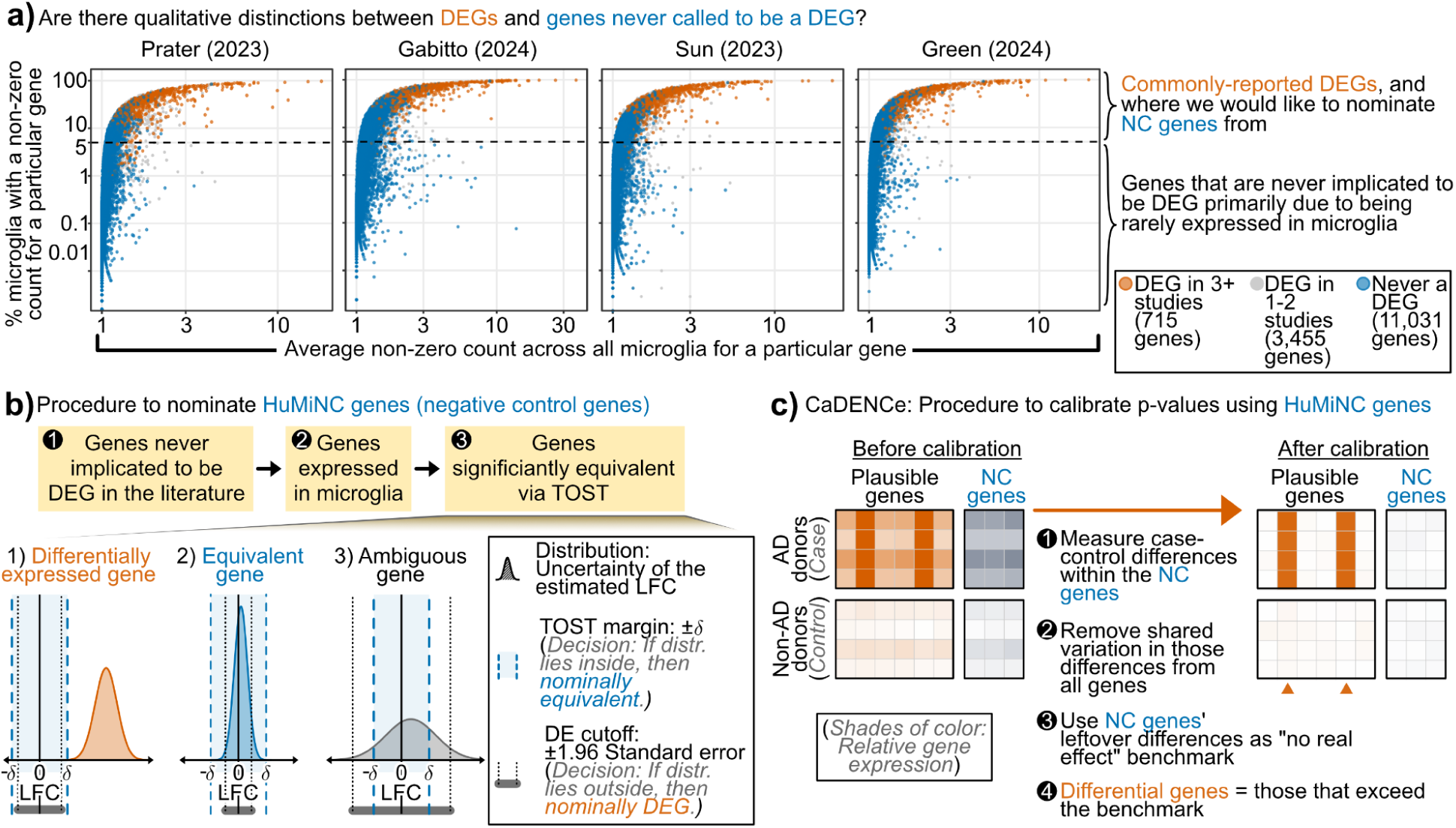
The procedure to nominate negative controls (HuMiNC) and use them for calibrating p-values (CaDENCe). **a)** The percentage of microglia with a non-zero count and the mean count among the microglia with a non-zero count in each dataset. Genes are colored by the number of published studies that reported them as a DEG: three or more (orange), one or two (grey), or none (blue). The dashed line marks detection in 5% of microglia, the threshold above which negative controls are nominated. **b)** Three criteria of the nomination (top) and a schematic of the third criterion (bottom). Each curve is the sampling distribution of the estimated log fold-change (LFC) of one gene, the blue dashed lines mark the equivalence margin *±δ* of TOST, and the dotted lines and grey bar mark the DE cutoff of 1.96 standard errors on either side of zero. A gene is differentially expressed when its distribution lies outside the cutoff (left), equivalent when its distribution lies inside the margin (middle), and neither when its distribution is too wide for either decision (right). **c)** Schematic of the calibration, CaDENCe, which uses the 275 HuMiNC genes as its controls.

We require detection in microglia because the purpose of the calibration is to standardize the evidence needed to call a DEG across datasets. The deviation from zero of a gene that is stably expressed in a dataset is partial evidence of unmeasured confounders in that dataset, and the negative controls measure the size of this deviation, which every other gene must exceed to be called. A gene that is never expressed in microglia is never called a DEG, whether or not the analysis is calibrated, but it cannot serve this purpose: the null distribution of a DE test statistic depends on the expression level of the gene, so the controls calibrate only the genes whose expression levels they span. After applying TOST, we found that at a false discovery rate of 0.05, 62 genes were equivalent in Gabitto, 1,096 in Sun, 2,592 in Green, and none in Prater, whose 22 donors give confidence intervals too wide to fit inside the margin (Supplementary Fig. S2). We therefore require equivalence in at least two of the four datasets, which yields 275 negative controls, the HuMiNC genes, that are used for every dataset.

The 275 negative controls then calibrate the DE analysis of each dataset in four steps, a procedure we name CaDENCe (Fig. 3c; Methods). First, the leading factors of the controls’ expression across donors are estimated after the measured covariates are regressed out, as in surrogate variable analysis and in the removal of unwanted variation with control genes^15,16,30^, with one factor for every eight residual degrees of freedom and at most eight factors. Second, these factors enter the DESeq2 design as covariates, which removes from every gene the variation among donors that the controls share and the measured covariates omit. Third, the mean and the standard deviation of the controls’ z-scores from this fit are modeled as functions of log expression, which gives every other gene the null distribution that its z-score would follow if its expression were unrelated to AD. Fourth, each gene receives a p-value from the deviation of its z-score from this fitted null, and DEGs are called by the Benjamini-Hochberg procedure at a false discovery rate of 0.05.

### 2.4 The negative controls are genes of core cellular processes and show no excess association with age

In the pursuit of designing a rigorous set of negative controls, we first considered genes of the core transcriptional machinery as potential candidates because microglia require them regardless of their state. For instance, consider *GTF2F2*, which encodes a subunit of the general transcription factor TFIIF: its log fold-change between AD and control donors was close to 0 in Prater, Gabitto, Sun, and Green, with a confidence interval inside the TOST margin of ±*δ* in every dataset aside from Prater, the dataset with the fewest donors (Fig. 4a,b). Our nomination procedure extends this example to every gene with the same evidence, without requiring prior knowledge of its function.

**Fig. 4.**
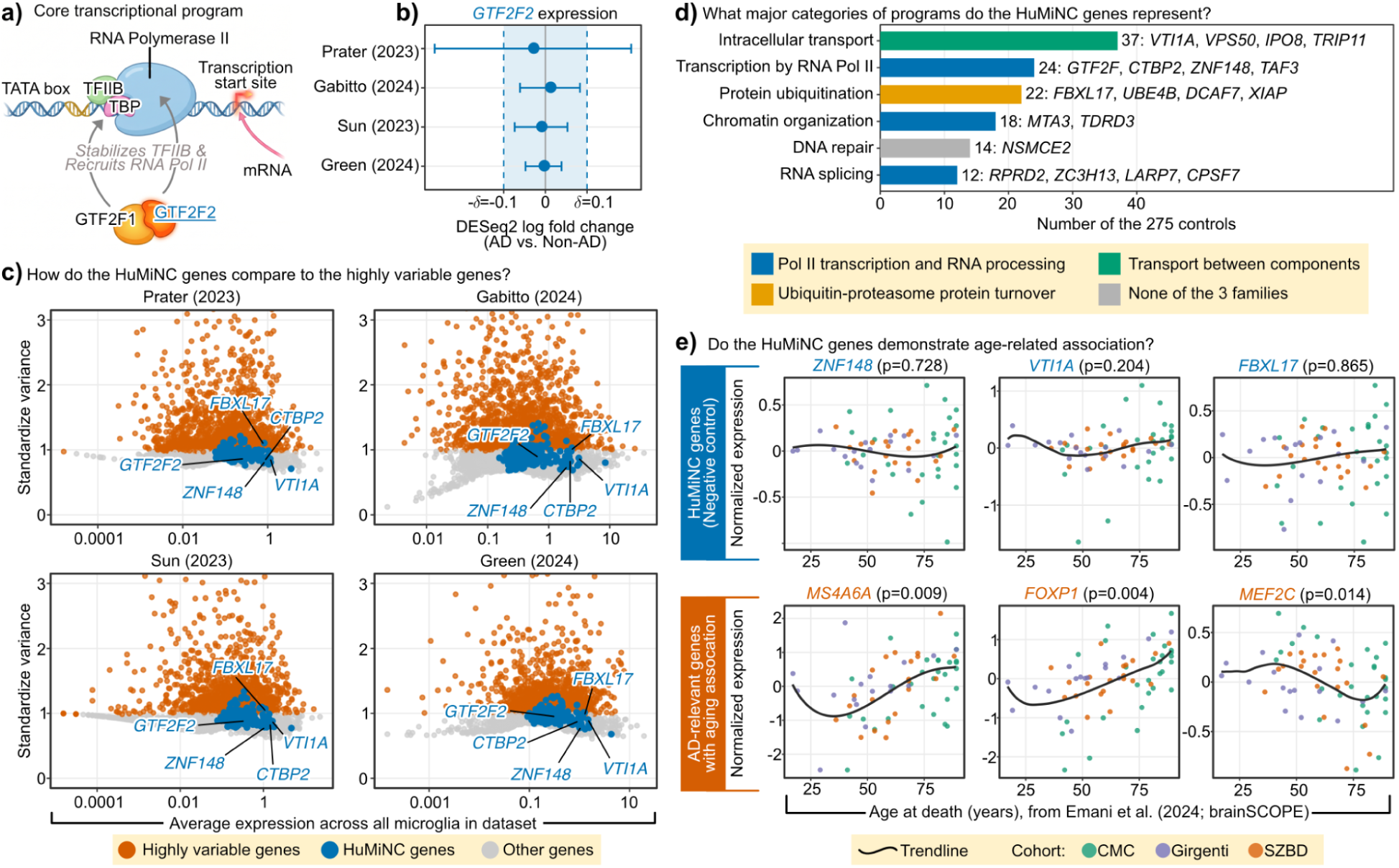
The HuMiNC genes belong to core cellular processes, are rarely highly variable, and show no association with age. **a)** Schematic of the role of *GTF2F2*, an example HuMiNC gene. **b)** Log fold-change of *GTF2F2* between AD and control donors estimated by DESeq2 in each dataset, on the natural-log scale, with a horizontal bar for its 95% confidence interval. The band denotes the equivalence margin of *±δ* = *±*0.1. **c)** Standardized variance of each of the 5,256 tested genes against its average expression across the microglia of each dataset. Points are colored by gene set: highly variable genes of the dataset (orange), the HuMiNC genes (blue), and the other genes (grey). **d)** Number of the 275 HuMiNC genes in each of six Gene Ontology biological processes. **e)**Expression against age at death in the microglia of 66 donors without a neurological diagnosis from three datasets of brainSCOPE^31^. Each point is a donor colored by dataset, the black curve is the fitted trend, and the p-value in each panel title comes from a permutation test of the association with age (999 permutations). HuMiNC, human microglia negative controls; TFIIB and TFIIF, general transcription factors IIB and IIF; TBP, TATA-box binding protein. CMC, CommonMind Consortium; SZBD, dataset of donors with schizophrenia or bipolar disorder and control donors, multiplexed with MULTI-seq.

The 275 nominated negative controls are well expressed in microglia and vary little from one nucleus to the next. A negative control was detected in a median of 18.7% of microglial nuclei, against 5.2% for the 15,204 genes measured in all four datasets and 41.0% for the 735 genes that three or more studies reported as DEGs (Supplementary Fig. S5). Between 43 and 77 of the 275 were among the 2,000 most variable genes of a dataset, against 105 expected if the controls were drawn at random from the 5,256 tested genes (hypergeometric *p* ≤ 2 × 10*^−^*^4^ in each dataset; Fig. 4c).

The negative controls are genes of the cellular machinery that every microglial state requires, which we summarize in three families. The first family is transcription by RNA polymerase II and RNA processing, with *GTF2F2* and *TAF3*, subunits of the general transcription factors TFIIF and TFIID^32–34^, and the transcriptional regulators *CTBP2* and *ZNF148* ^35,36^. The second family is protein turnover by the ubiquitin-proteasome system, with the ubiquitin chain-elongation factor *UBE4B* and *FBXL17*, the substrate adaptor of an SCF ubiquitin ligase, which is built on cullin 1^37^. The third family is transport between cellular compartments, with the Golgi SNARE *VTI1A*^38,39^ and *VPS50*, a subunit of the complex that recycles endosomes. Six Gene Ontology processes of these families contain 127 of the 275 controls, the largest being intracellular transport (37 controls), transcription by RNA polymerase II (24), and protein ubiquitination (22) (Fig. 4d; Supplementary Fig. S4). When all genes were ranked by their evidence of equivalence, transcription, splicing, and chromatin gene sets were concentrated at the equivalent end of the ranking, and inflammatory, interferon, and receptor-signaling gene sets at the opposite end (Supplementary Fig. S6). The controls are spread across these processes instead of concentrated in one of them, as no Gene Ontology biological process was enriched among the controls at an adjusted p-value of 0.05 (smallest adjusted *p* = 0.10). Part of the expression profile of AD microglia has been attributed to an enhanced aging process^40^, in which case a gene that AD leaves unchanged is expected to be stable with age as well. We tested this supporting hypothesis in microglia from 66 donors without a neurological diagnosis, aged 17 to 89 years, in three datasets of the brainSCOPE resource^31^ (Supplementary Fig. S8). Expression changed with age (permutation *p* ≤ 0.05) for 4.0% of the 250 negative controls measured there, close to the 5% expected of genes unrelated to age, against 11.3% of the 292 genes that four or more studies reported as DEGs (Fisher’s exact test, *p* = 0.002; Fig. 4e; Supplementary Fig. S10). The published DEGs with the smallest age p-values included *CECR2*, whose expression declined with age, and *FOXP1* and *MS4A6A*, whose expression rose with age (permutation *p* = 0.01, 0.02, and 0.03; Supplementary Fig. S9 shows *CECR2*). Fig. 4e shows three HuMiNC genes whose expression did not change with age, *ZNF148*, *VTI1A*, and *FBXL17*, beside three AD-associated genes whose expression did, *MS4A6A*, *FOXP1*, and *MEF2C*. Two of the three have earlier support: *MS4A6A* was reported to rise with age in human microglia^40,41^, and *FOXP1* is higher in the microglial population that becomes predominant in the human hippocampus between 50 and 75 years of age^42^, so part of their reported association with AD may reflect an aging-like process or the ages of the donors.

### 2.5 The negative controls are well expressed across the microglial states of each dataset

A negative control should also be expressed at a similar level in every microglial state, because the proportions of these states differ between AD and control donors: the lipid-processing state of Sun and the disease-associated supertype of Gabitto are more abundant in AD, and the two lipid-associated subpopulations of Green are associated with amyloid-*β* and tau pathology^3,5,6^. A gene expressed mostly in one such state would therefore differ between AD and control donors in pseudobulk through the composition of the microglia alone, without a change of expression within any state. We first examined the HuMiNC genes in Sun, using the twelve microglial states that the authors annotated (Fig. 5a). Three HuMiNC genes, *GTF2F2*, *FBXL17*, and *CTBP2*, were detected in the nuclei of every state, without concentration in one region of the UMAP (Fig. 5b). In contrast, three canonical markers were concentrated in the states they mark: *P2RY12* in the homeostatic state, *PTPRG* in the lipid-processing state, and *IFI44L* in the antiviral state, which responds to interferon^3,5^.

**Fig. 5.**
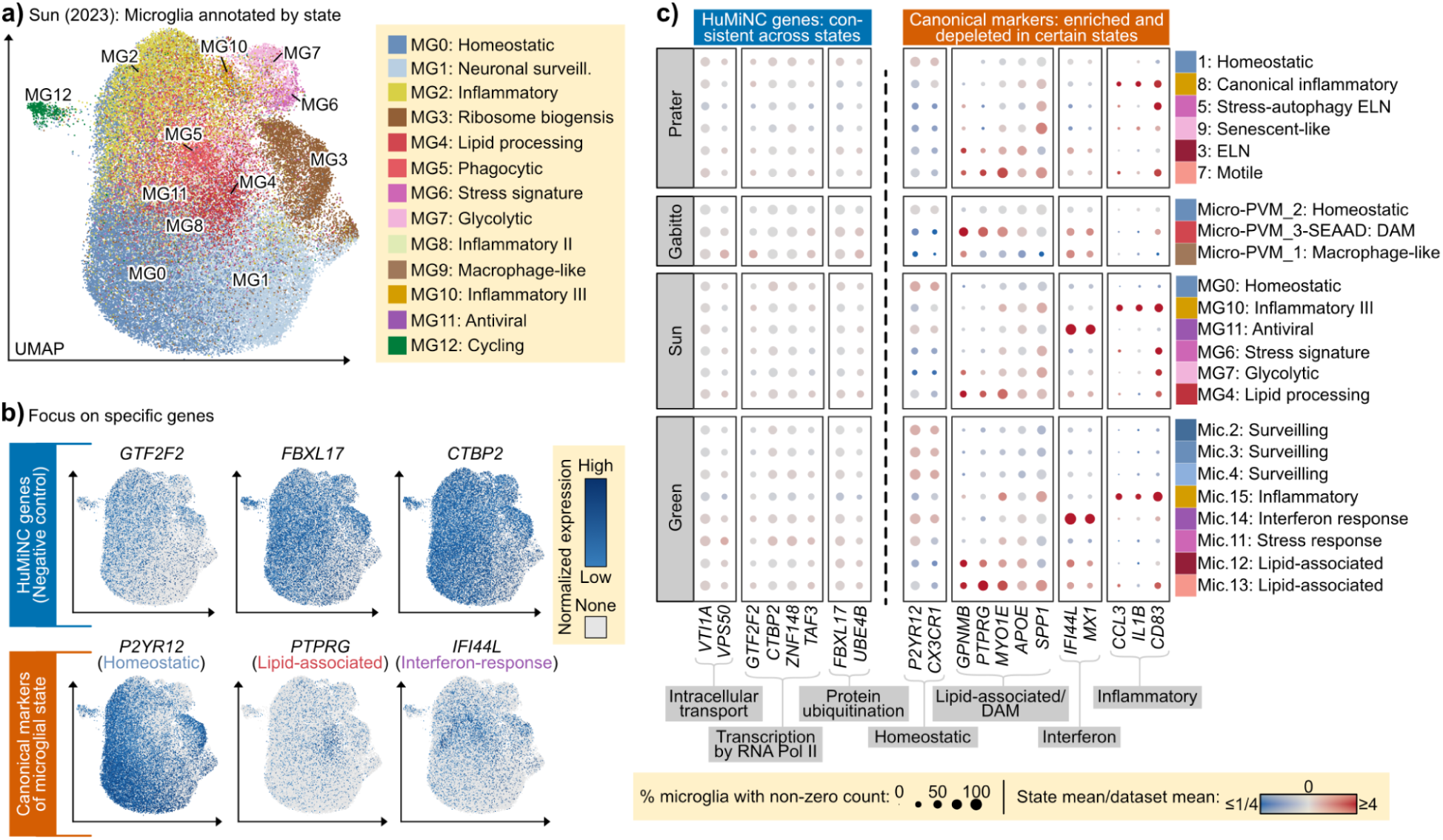
The HuMiNC genes are expressed across the microglial states of each dataset, unlike canonical state markers. **a)** UMAP of the microglia of Sun, colored by the twelve states that the authors annotated^3^. **b)** The same UMAP colored by the log-normalized expression of three HuMiNC genes (top) and three canonical state markers (bottom), with nuclei of zero count in grey. **c)** HuMiNC genes and canonical state markers, in selected author-annotated states of each dataset. Size is the percentage of the nuclei with a non-zero count, and color is the ratio of the mean log-normalized expression of the gene in the state to its mean over all microglia of the dataset. DAM, disease-associated microglia; ELN, endolysosomal network; Pol II, RNA polymerase II.

To test whether this uniformity holds beyond Sun, we repeated the comparison in all four datasets, using in each the state annotation of its own authors^3–6^, and compared the mean expression of each gene in a state with its mean over all microglia of the dataset (Fig. 5c; Methods). Eight HuMiNC genes from three core cellular processes stayed close to the dataset mean in every state of every dataset, whereas the homeostatic, lipid-associated, interferon, and inflammatory markers were enriched in the states they mark, in several cases by 4-fold or more, and depleted in others. Supplementary Fig. S11 shows the same comparison for all 41 states, and Supplementary Figs. S12, S13, and S14 show the UMAPs of Prater, Gabitto, and Green. The states with the lowest sequencing depth, such as cluster 2 of Prater, had a lower percentage of nuclei with a non-zero count for the HuMiNC genes and the markers alike, so this percentage reflects depth as well as state.

### 2.6 Calibration with the negative controls reduces false DEGs under permuted status more than calibration with housekeeping genes

Housekeeping genes are the established alternative to nominating negative controls, so we asked whether a published housekeeping list could serve as the control set for microglia in AD. We use the findings of Lin et al.^18^ to define the housekeeping genes, where the authors measured which genes were stably expressed across single-cell datasets from several tissues. Because this list was built from tissues and cell types other than microglia and without reference to AD, a gene on this list may be weakly expressed in microglia or may change in AD microglia.

The published housekeeping list overlaps little with the negative controls. Among the 3,561 tested genes that are detected in at least 5% of microglia in all four datasets, 318 were on the list of 1,076 genes stably expressed across single-cell datasets^18^, and 31 of the 275 HuMiNC genes were among them, an overlap compatible with chance (odds ratio 1.33, 95% confidence interval 0.87 to 1.98; two-sided Fisher’s exact test, *p* = 0.15; Methods). *GTF2F2*, for example, is on the HRT Atlas^19^ for housekeeping genes and is absent from the single-cell list. Housekeeping genes are also detected less often in microglia: a stably expressed gene of Lin et al. was detected in a median of 13.2% of microglial nuclei, against 18.7% for a HuMiNC gene (Fig. 6a), and only 360 of the 1,076 were among the 5,256 genes tested in the four datasets.

**Fig. 6.**
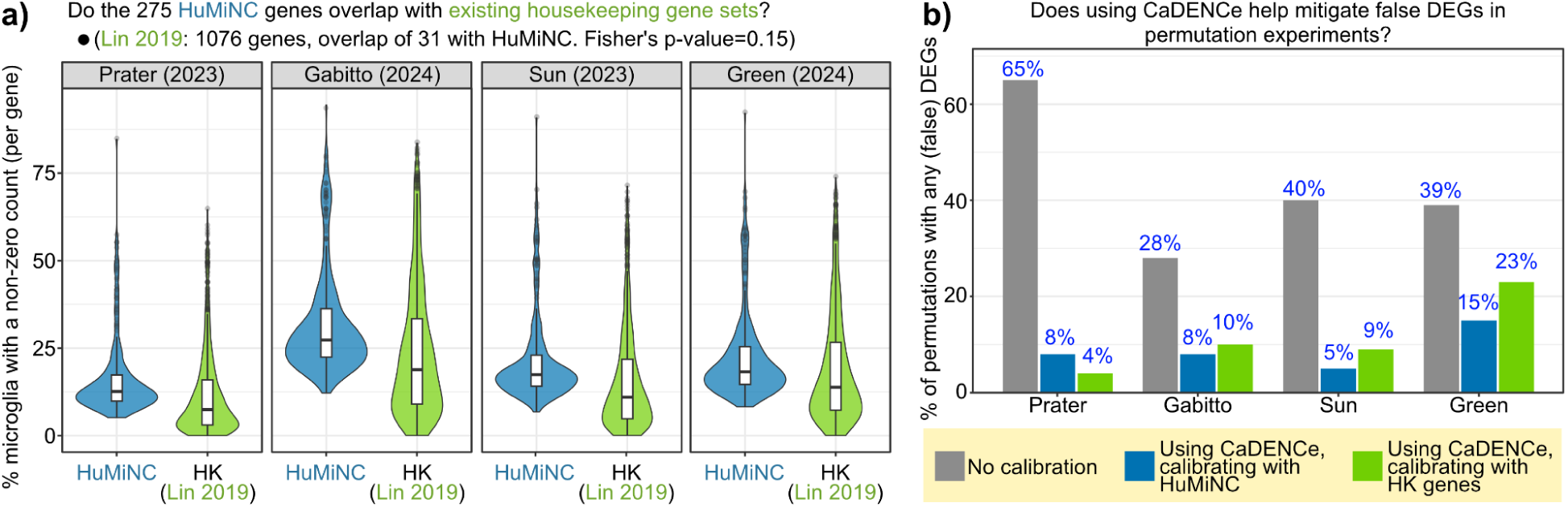
The HuMiNC genes compared with housekeeping genes, in their detection across microglia and as the controls of the calibration under permuted status. **a)** Percentage of microglia with a non-zero count for each of the 275 HuMiNC genes (blue) and each stably expressed gene of Lin et al.^18^ (HK, green), in each dataset. Each violin is the distribution over the genes of a set, and each box spans the quartiles with the median as a line. **b)** Percentage of 100 permutations of the case-control status in which at least one DEG was called, in each dataset, for DESeq2 alone (grey), for CaDENCe with the HuMiNC genes as controls (blue), and for CaDENCe with housekeeping genes in place of the HuMiNC genes (green). HuMiNC, human microglia negative controls; CaDENCe, calibrated differential expression with negative controls; HK, housekeeping genes.

We then repeated the calibration (CaDENCe) with the housekeeping list in place of the 275 negative controls and compared the results under permuted status, where every DEG is a false discovery. With the negative controls, CaDENCe called no DEG in 92, 92, 95, and 85 of 100 permutations of Prater, Gabitto, Sun, and Green, and at most one DEG in 96, 97, 98, and 91 of them (Fig. 6b; Methods). The calibration with the negative controls is not exact, as a few permutations still produced long lists, the longest being 45 DEGs in one permutation of Green. With the 360 stably expressed genes of Lin et al. that are among the tested genes as the controls, at least one DEG was called in 4, 10, 9, and 23 of 100 permutations of Prater, Gabitto, Sun, and Green, against 8, 8, 5, and 15 with the negative controls (Fig. 6b), so the negative controls gave fewer false DEGs than the housekeeping genes in three datasets and not in Prater.

### 2.7 Calibration increases the agreement of DEGs between datasets

A DEG that CaDENCe calls in one dataset is found again in other datasets more often than a DEG of DESeq2 alone (Fig. 7a). We measured this replication in seven additional snRNA-seq datasets of microglia from AD and control donors, which took no part in nominating the HuMiNC genes: Mathys 2019, Mathys 2024, Lau, Zhou, Morabito, Gazestani, and Lee^2,22–27^ (Supplementary Table S2; Methods). Each additional dataset was analyzed with DESeq2 alone and with CaDENCe, using the same 275 HuMiNC genes, and a DEG called in one of the four datasets was counted as replicated in an additional dataset when its p-value there was below 0.05 with the same direction under the same analysis. Over the four datasets, the DEGs of CaDENCe replicated in 34% of the pairs of a DEG and an additional dataset (169 of 493), against 10% for the DEGs of DESeq2 alone (435 of 4,399). The share was higher with CaDENCe for the DEGs of Gabitto (43% against 7%), Sun (34% against 18%), and Green (39% against 11%), and it was not higher for the DEGs of Prater (13% against 14%), the smallest dataset with 22 donors. Because Mathys 2024 shares most of its donors with Sun, we repeated the comparison without it, which gave 28% for CaDENCe against 10% for DESeq2 alone (Supplementary Fig. S17). The two shares come from lists of different lengths, 93 distinct DEGs for CaDENCe against 557 for DESeq2 alone, and a p-value below 0.05 with a given direction is also more frequent by chance under CaDENCe (8.5% of the pairs against 2.8%).

**Fig. 7.**
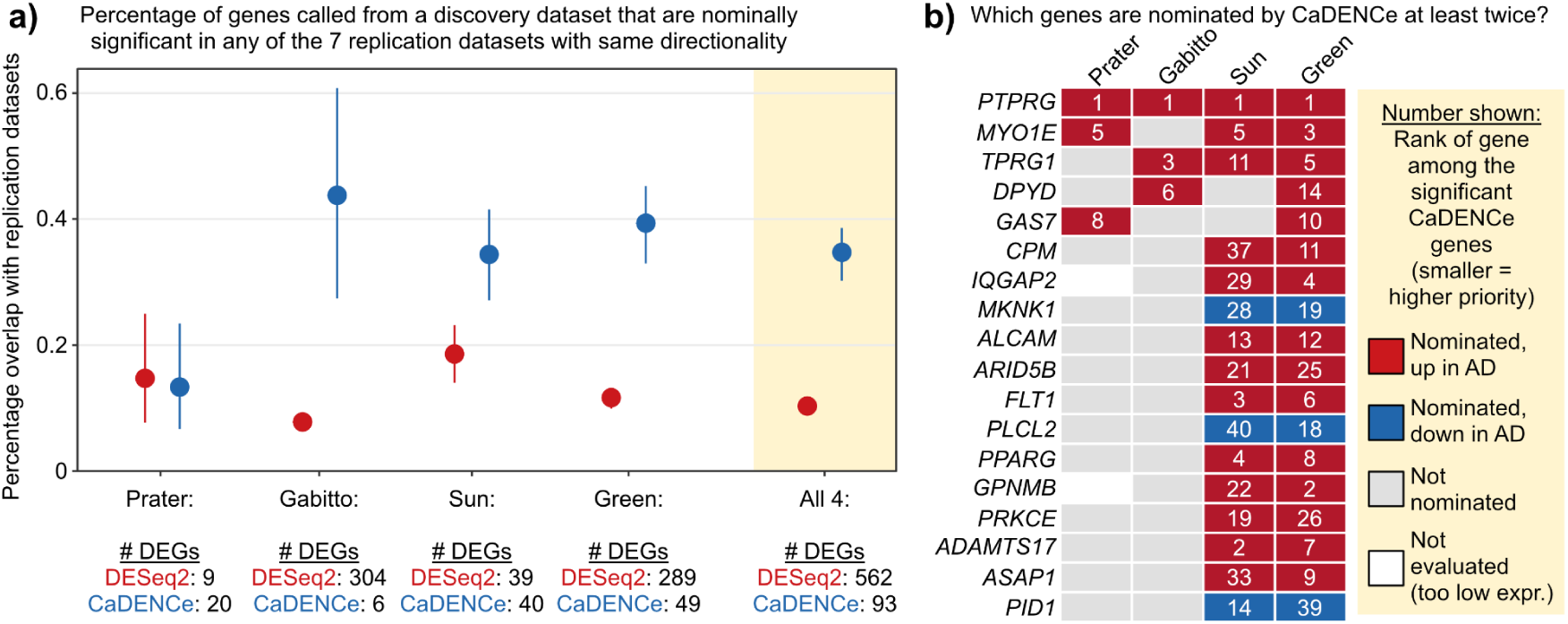
Replication of the DEGs called by DESeq2 alone and by CaDENCe. **a)** Share of the DEGs called in each of the four datasets, and in all four together (shaded), that have a p-value below 0.05 with the same direction in the seven additional datasets, for DESeq2 alone (red) and for CaDENCe (blue). Each point is the share among the pairs of a DEG and an additional dataset that tests it, with a vertical bar for its 95% Wilson interval. The number of DEGs of each analysis is printed below each dataset. **b)** The 18 genes that CaDENCe calls in at least two of the four datasets (rows), in each dataset (columns). A cell is red when the gene is called with higher expression in AD, blue when it is called with lower expression in AD, grey when it is tested and not called, and white when its expression is too low to be tested. The number in a red or blue cell is the rank of the gene by calibrated p-value among the DEGs of that dataset, where 1 is the smallest p-value.

Of the 93 genes that CaDENCe called in at least one of the four datasets, 18 were called in at least two, each with the same direction in every dataset that called it (Fig. 7b). *PTPRG*, which encodes a receptor protein tyrosine phosphatase, was higher in AD with the smallest calibrated p-value in all four datasets, and it was among the most upregulated microglial genes in the first snRNA-seq study of AD^2^. *MYO1E* and *TPRG1* were higher in AD in three datasets, and twelve further genes were higher in AD in two. Seven of the fifteen genes higher in AD mark the lipid-associated and disease-associated states of microglia that expand in AD: *PPARG*, a nuclear receptor that regulates lipid metabolism, marks the lipid-processing state of Sun^3^, *TPRG1*, *CPM*, and *GPNMB* mark the two subpopulations of Green that are most strongly associated with amyloid-*β* and tau^5^, and *PTPRG*, *MYO1E*, and *DPYD* mark the motile and endolysosomal clusters of Prater^4^. A state defined by high *GPNMB* expression was also reported to expand in AD in two of the additional datasets^25,27^, and *ARID5B* was proposed as a regulator of its expression program^43^. Four further genes have earlier reports in AD microglia: *FLT1* was higher in the microglia of sporadic and autosomal dominant AD^44^, *PRKCE* was upregulated in the two subpopulations of Green named above^5^, *IQGAP2* rose with amyloid-*β* or tau pathology^45,46^, and *GAS7* was upregulated in association with amyloid-*β* load^46^. The remaining genes are *ALCAM*, *ASAP1*, and *ADAMTS17*, which were higher in AD in Sun and Green, and *MKNK1*, *PID1*, and *PLCL2*, which were lower in AD in both. For *ALCAM*, *ASAP1*, and *ADAMTS17*, we found no earlier report in AD microglia: *ALCAM* encodes an adhesion molecule that also acts as a receptor for S100B^47^ and whose plasma level is higher in AD^48^, *ASAP1* encodes an adaptor found at the podosomes of macrophages and of human microglia derived from stem cells^49^, and *ADAMTS17* encodes a secreted metalloprotease of the extracellular matrix^50^. In the additional datasets, Lee called 7 of the 18 genes and Mathys 2024 called 12, all in the direction of the four datasets (Supplementary Fig. S18).

These 18 genes are not new, as each was reported as a DEG by two to seven of the eight published studies of Fig. 1, and the purpose of CaDENCe with the HuMiNC genes is to align the DE results of different datasets. CaDENCe called fewer DEGs than DESeq2 alone, and the number of DEGs became more similar across datasets: 20, 6, 40, and 49 in Prater, Gabitto, Sun, and Green, against 9, 304, 39, and 289 for DESeq2 alone (Supplementary Fig. S15 shows the fitted null of each dataset). Sun and Green, which both come from ROSMAP, show this alignment most clearly, as they shared 22 of their 39 and 289 DEGs under DESeq2 alone (Jaccard index 0.07) and 16 of their 40 and 49 DEGs under CaDENCe (Jaccard index 0.22). Because these two datasets share 205 donors, the 13 of the 18 genes that were called only in Sun and Green have no support from independent donors. A DEG of DESeq2 alone that CaDENCe does not call is not thereby a false discovery (Supplementary Fig. S16 compares the two p-values of each gene). The HuMiNC genes instead give every dataset the same reference, whose z-scores set the scale against which the other genes of that dataset are judged, so that a DEG reported from one dataset is more likely to be found again in another.

## 3 Discussion

Negative controls have a long history in genomics, and the control sets in use have been defined in three ways. The first is by design, as with spike-in RNAs added to each sample in known amounts, which were found too few and too variable to estimate unwanted variation in RNA-seq^16^. The second is by prior knowledge, as with housekeeping genes, which were used to correct microarray data^15^ and have since been catalogued from bulk tissues^17,19^ and from single-cell atlases^18^. The third is empirical, as with the genes least associated with the covariate of interest in a first analysis of the same data^16^. Once a control set is given, it serves either to estimate unwanted factors^15,16^ or to supply a sample of null statistics for multiple testing^20,21^. Our nomination differs from these three definitions in requiring statistical evidence of no change that is specific to the cell type and the disease and that holds in more than one dataset.

Microglial DEGs reported for AD overlap little across studies, and the analyses above trace part of this disagreement to the calibration of the DE test itself. With the case-control status permuted, a pseudobulk analysis that adjusts for the usual covariates nominated DEGs in a quarter to two thirds of permutations, depending on the dataset. Negative control genes address this miscalibration in two ways: their shared variation estimates the characteristics of the donors that the model omits, and their test statistics show how the statistic of an unchanged gene is distributed in the dataset at hand. The 275 negative controls that we nominate, the HuMiNC genes, are expressed in microglia, are rarely highly variable, belong to core cellular processes, and are stable with age in donors without a neurological diagnosis. Under the observed status, a DEG called by CaDENCe in Gabitto, Sun, or Green was found again with the same direction in seven additional datasets two to six times as often as a DEG of DESeq2 alone, whereas the DEGs of Prater, the smallest dataset, replicated equally often under the two analyses.

The two components of the calibration, CaDENCe, follow established uses of control genes. First, removing unwanted variation with factors estimated from control genes was introduced for microarrays^15^ and extended to RNA-seq counts within a generalized linear model^16^, and surrogate variable analysis estimates similar factors without controls^30^. Second, the negative controls offer an “empirical null distribution”^51^, from which all other genes can be compared against. These methods assume that the negative controls are given, and in practice these controls are spike-ins, housekeeping genes, or the genes least significant in the same data. Our contribution is the nomination: an equivalence test turns the absence of a difference into a claim with an error rate, the margin states which difference counts as negligible, and the requirement of agreement across datasets keeps a gene from being nominated because one dataset was noisy. The resulting list is specific to microglia and to AD, unlike housekeeping lists compiled across tissues, which share few genes with it and are less consistently expressed in microglia.

One might ask why negative controls cannot simply be nominated by permuting case-control status across donors, since random permutation severs the link between disease labels and gene expression and thus makes every gene null by construction. However, although permuted datasets generate null test statistics conceptually, they cannot supply negative controls for calibrating the observed data. Because permutation applies uniformly to the entire transcriptome, it cannot separate genes that are genuinely invariant to AD pathology from those that are differentially expressed. Moreover, CaDENCe requires negative controls to estimate the unmeasured donor-level variation that confounds the *observed* case-control comparison and to model how an unaffected gene behaves in that dataset. We therefore nominate the HuMiNC genes directly from the observed cohorts, ensuring that the resulting reference set captures true disease-independent baseline variation.

This study has three main limitations. First, the agreement between datasets was largest for Sun and Green, which both draw on the Religious Orders Study and the Rush Memory and Aging Project (ROS-MAP) and share 205 donors, and 13 of the 18 genes called in at least two datasets were called in these two only. The participants of these two studies who came to autopsy had 16.9 years of education on average, 94.8% of them identified as non-Latino White, and their mean age at death was 89.1 years^52^, so the 275 negative controls, nearly all of which are equivalent in both Sun and Green, may not transfer to other populations. Second, we restricted the analysis to DESeq2, which suits the framework because TOST requires only a log fold-change and its standard error, and we have not tested whether the estimates of other methods, such as dreamlet or NEBULA^8,9^, nominate the same controls. Third, we tested all microglia of a donor together and not each microglial state separately, so a gene that is equivalent in pseudobulk can still change within one state. Two further choices are provisional: the nominated set depends on the margin, and the constants of the calibration were fixed on the same four datasets whose DEGs we report.

Notably, our framework applies beyond microglia and AD, because expression measured in post-mortem human tissue reflects how the tissue was collected and stored, the post-mortem interval, and decades of exposures and comorbidities that differ among donors and are mostly unrecorded, in addition to the disease. These sources of variation differ from one dataset to the next, which is one reason that DEG lists from single datasets disagree. Nominating negative controls requires only a log fold-change and a standard error per gene from several datasets of the same cell type, which are available for the other cell types of the AD brain and for other neurodegenerative and psychiatric diseases studied in post-mortem tissue. Taken together, our results show that a set of genes with evidence of unchanged expression gives every dataset the same statistical reference, which reduces the differences between datasets that originate in the donors and the tissue and helps to identify the changes in expression that are shared across datasets.

## 4 Methods

### 4.1 Ethical approval

This study is a secondary analysis of published, de-identified snRNA-seq data from post-mortem and biopsy human brain tissue. Each original study obtained informed consent from the donors or their next of kin and approval from its institutional review board, as described in the respective publications^2–6,22–27,31^.

### 4.2 Details about overlap analysis

We collected the microglial DE results of eight snRNA-seq studies of human AD prefrontal cortex from the supplementary tables of each publication^2,3,22–27^. A gene was counted as a DEG of a study when the study reported it for the comparison of AD with control donors in microglia at an adjusted p-value below 0.05, in either direction. For the agreement in direction, each pair of studies was compared on the genes that either study reported as a DEG and for which both published an effect size, and the sign agreement is the share of these genes whose two effect sizes have the same sign.

### 4.3 Datasets and preprocessing

The four datasets used for nomination and calibration are Prater^4^, Gabitto^6^, Sun^3^, and Green^5^. After quality control, they contained 127,367 microglial nuclei from 22 donors (12 AD), 41,187 nuclei from 80 donors (53 AD), 64,860 nuclei from 340 donors (204 AD), and 81,625 nuclei from 428 donors (276 AD), respectively. We note that while the original paper^6^ describes the middle temporal gyrus, the Allen Institute has also published data for the dorsolateral prefrontal cortex, which is the brain region used in our paper. Microglia were taken from the annotation of the original authors in each dataset. In Prater, nuclei were enriched for microglia by fluorescence-activated sorting for PU.1 before sequencing, and we used the nuclei of the ten microglial clusters of that study^4^. In Gabitto, we used the nuclei of the microglia and perivascular macrophage (Micro-PVM) class of the SEA-AD taxonomy, after removing the neurotypical reference donors to which the taxonomy is anchored^6^. In Sun, we used the nuclei that the authors identified as microglia by in silico sorting of their ROSMAP atlas, which they divided into twelve microglial states^3^. In Green, we used the nuclei that the authors classified as microglia in the dorsolateral prefrontal cortex, which they divided into sixteen microglial subpopulations^5^. In Sun and Green, donors with fewer than 50 microglia were removed. In every dataset, a donor was classified as AD or control by a binary summary of the CERAD score of neuritic plaque density. Donors with a CERAD score of none or sparse (0 or 1) were classified as control, and donors with a score of moderate or frequent (2 or 3) were classified as AD. All analyses used the same 5,256 genes in the four datasets. These 5,256 genes were selected in three steps: we kept the genes with a non-zero count in all four datasets, selected the 3,000 most variable of these genes in each dataset with SCTransform, and took the union of the four lists together with the genes that three or more of eight published studies of AD microglia reported as DEGs.

### 4.4 Pseudobulk differential expression

Counts were summed over the microglia of each donor into one pseudobulk sample, and the pseudobulk samples were analyzed with DESeq2^7^. The design included sex and *APOE ε*4 carrier status as categorical covariates, age at death and post-mortem interval as numerical covariates scaled to unit variance, and the case-control status. We used the Wald test of the coefficient of the case-control status without shrinkage of the log fold-change and with independent filtering turned off, so that every gene received a p-value. The z-score of a gene is its log2 fold-change divided by its standard error, and DEGs were called by the Benjamini-Hochberg procedure^53^ at a false discovery rate of 0.05.

### 4.5 Permutation of donors

Within each dataset, the case-control status was permuted uniformly at random across donors, so that each donor kept its nuclei, covariates, and batch, and the numbers of AD and control donors were unchanged. We drew 100 permutations per dataset (random seeds 1 to 100) and repeated the full DESeq2 analysis on each. For each permutation we recorded the number of DEGs, the share of genes with a p-value below 0.05, and the median and standard deviation of the z-scores. Every gene is null in permuted data, so every DEG is a false discovery and the false discovery proportion equals 1 when at least one DEG is reported and 0 otherwise. In this permuted null data, the false discovery rate then equals the probability of reporting at least one DEG. Hence, a calibrated analysis reports no DEG in at least 95% of permutations, which is the reference shown in Fig. 2a.

We note that these random permutations of the case-control status can sometimes yield more DEGs than the observed status itself. This is because a random permutation of the status can align by chance with a characteristic of the donors that the DESeq2 model omits, such as a non-linear effect of aging or unobserved covariates such as polygenic risk. If such a scenario happens, every gene affected by this latent covariate receives a large test statistic. The observed status is as exposed to this phenomenon as a permuted status, which is why the miscalibration under permutation is a concern for the analysis of the observed data. However, a shift or inflation shared by all genes could be estimated and removed if each dataset contained a set of genes known to be unchanged between AD and control donors.

### 4.6 Summarizing genes across the four datasets

For each gene and dataset we computed the percentage of microglial nuclei with a non-zero count and the mean count among the nuclei with a non-zero count. A gene is called detected in a dataset when at least 5% of the microglial nuclei of that dataset have a non-zero count. The 2,000 highly variable genes of each dataset were selected with the variance-stabilizing method of Seurat^54^ among the 5,256 tested genes, and the number of negative controls among them was compared with a hypergeometric distribution.

### 4.7 TOST via DESeq2

We describe the two one-sided tests (TOST) procedure below. TOST was introduced by Schuirmann to establish the bioequivalence of two drug formulations^28^, was later characterized as an intersection-union test^55^, and is now a standard procedure of equivalence testing in bioequivalence trials and in psychology^29,56^.

Let *β̂_g_* be the log2 fold-change of gene *g* between AD and control donors estimated by DESeq2 and *s_g_* its standard error. For a margin *δ >* 0, the equivalence test of gene *g* has the hypotheses

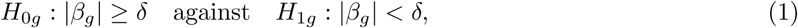

so that rejecting the null hypothesis supports a difference smaller than the margin. TOST^28^ computes

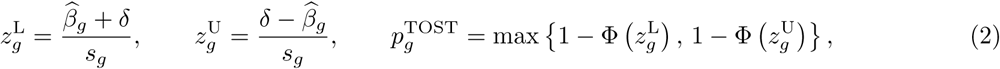

where Φ is the standard normal distribution function. The test rejects at level *α* exactly when the 1 − 2*α* confidence interval of *β_g_* lies inside (−*δ, δ*), which requires a standard error small enough for the interval to fit and is why a small dataset nominates few genes. We set *δ* = 0.1 on the natural-log scale, which is 0.1*/* log 2 = 0.144 on the log2 scale of *β̂_g_* and corresponds to a change in expression of about 10%. The p-values of Eq. (2) were adjusted across genes by the Benjamini-Hochberg procedure within each dataset, and a gene is called equivalent in a dataset at an adjusted p-value of at most 0.05. The estimates came from the DESeq2 fit described above, with the same covariates. For the sensitivity analysis, Eq. (2) was recomputed from the same estimates for margins between 0.025 and 0.3.

### 4.8 Nomination of negative controls

A gene is one of the 275 negative controls (HuMiNC) when it satisfies three criteria: it is equivalent in at least two of the four datasets, it is detected in at least 5% of microglia in all four datasets, and no published study reported it as a microglial DEG. Because Prater had no equivalent gene, the first criterion is in effect equivalence in at least two of Gabitto, Sun, and Green. The same 275 controls calibrate each of the four datasets and the seven additional datasets.

### 4.9 Calibration with negative controls

The calibration, CaDENCe, takes the pseudobulk counts of a dataset, with one sample per donor, its covariates, and the 275 negative controls C, and proceeds in four steps. The design without control factors has *q* = 6 columns: the intercept, sex, *APOE ε*4 carrier status, post-mortem interval, age at death, and the case-control status.

#### Number of control factors

Let *K_ig_* be the count of gene *g* in donor *i*, *c_i_* the DESeq2 size factor of donor *i*, and *Y_ig_* = log_2_(*K_ig_/c_i_* + 1). The matrix *Y_C_* of the *n* donors by the control genes was regressed on the covariates of the design, excluding the case-control status, which gave the residual matrix *R_C_*. The number of control factors is

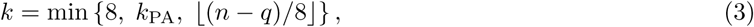

where *k*_PA_ is the number of factors of *R_C_* supported by parallel analysis^57^, the permutation procedure by which surrogate variable analysis chooses its number of surrogate variables^30^. Parallel analysis compares the share of variance of each singular vector of *R_C_* with the shares obtained in 100 permutations of the residuals of each gene across donors, drawn independently per gene, and *k*_PA_ is the number of leading singular vectors with a permutation p-value of at most 0.1 (function num.sv of the R package sva^58^ with method “be”). The third term of Eq. (3) allows one factor for every eight residual degrees of freedom, because each factor added to the design removes unwanted variation at the cost of one residual degree of freedom^15,16^. Neither *k*_PA_ nor *k* depends on the case-control status. In Prater, Gabitto, Sun, and Green, *n* − *q* was 16, 74, 334, and 422 and *k*_PA_ was 5, 8, 22, and 12, which gave *k* = 2, 8, 8, and 8.

#### Control factors

With the singular value decomposition *R_C_* = *UDV ^⊤^*, the first *k* columns of *U*, scaled to unit variance, were added to the design as covariates, and DESeq2 was refitted.

#### Fitted null

From this fit, let *z_g_* be the Wald statistic of the coefficient of the case-control status of gene *g* and *x_g_* the base-10 logarithm of its mean normalized count. The null mean *µ*(*x*) = *â*_0_ + *â*_1_*x* was fitted by least squares to the controls, and the null variance by a second least-squares fit to their squared residuals on the log scale,

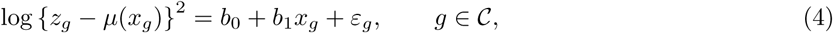

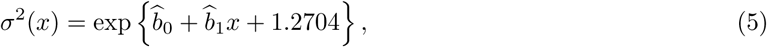

where 1.2704 = −E[log *χ*_1_^2^] corrects the bias of the logarithm of a squared normal variable. A gene outside C was tested when *x_g_* was at least the smallest value of *x* among the controls, and its p-value is

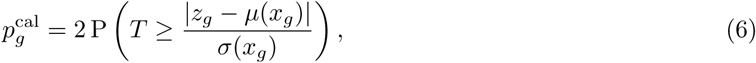

where *T* follows a *t* distribution with *n* − *q* − *k* degrees of freedom when *n* − *q* − *k <* 30 and a standard normal distribution otherwise. The *t* reference accounts for the dispersion that the Wald statistic treats as known, which matters in a small dataset, and it applied to Prater alone (*n* − *q* − *k* = 14). The control genes themselves were not tested.

#### Multiple testing

Among the tested genes, those with a mean count of at least 1.6 among the nuclei with a non-zero count entered the Benjamini-Hochberg procedure at level 0.05, which left 724, 1,951, 978, and 841 genes in Prater, Gabitto, Sun, and Green. This filter does not involve the case-control status, similar to the filtering that DESeq2 applies prior to multiple-testing correction^7^. The direction of a DEG is the sign of *z_g_* − *µ*(*x_g_*).

### 4.10 Housekeeping gene sets

We compared the negative controls with the published set of 1,076 human genes stably expressed across single-cell datasets, from the supplementary data of Lin et al.^18^. Overlaps with the 275 negative controls were tested with a hypergeometric distribution against the 3,561 tested genes that are detected in at least 5% of microglia in all four datasets. The overlap with the 1,076 stably expressed genes was also tested with a two-sided Fisher’s exact test within the same 3,561 genes. Of these 3,561 genes, 318 were on the list of 1,076, which gives a 2 × 2 table of 31 genes on both lists, 244 negative controls not on the list of stably expressed genes, 287 stably expressed genes that are not negative controls, and 2,999 genes on neither list.

The odds ratio was 1.33 (conditional maximum likelihood estimate, 95% confidence interval 0.87 to 1.98) with a two-sided *p* = 0.15, where the two-sided p-value sums the probabilities of the tables with the same margins that are no more probable than the observed table (fisher.test in R).

### 4.11 Comparison across microglial states

The microglial states of each dataset are those annotated by the original authors, and no dataset was reclustered: the ten clusters of Prater^4^, the supertypes of the Micro-PVM class of Gabitto^6^, the twelve states MG0 to MG12 of Sun (no state is named MG9), read from the authors’ metadata of their published microglia^3^, and the sixteen subpopulations Mic.1 to Mic.16 of Green^5^. The name of each state is the one given in its publication, and a name printed in parentheses in a figure is ours, for a state that the authors left unnamed.

For visualization only, each dataset was embedded separately with scVI^59^, fitted to the counts of the 5,256 tested genes with the donor as the batch, sex and *APOE ε*4 carrier status as categorical covariates, and age at death, post-mortem interval, and the number of genes detected in the nucleus as continuous covariates. The model had two hidden layers, 20 latent dimensions, and a dispersion per gene and state (per gene and donor in Prater), and the UMAP^60^ was computed from the nearest-neighbor graph of the latent space with the default settings of scanpy^61^. The embedding played no part in the nomination, the calibration, or the assignment of states.

Expression was log-normalized within each dataset: the counts of a nucleus over the 5,256 genes were divided by their total, multiplied by 10,000, and transformed by log(1 + *x*). In the UMAPs colored by one gene (Fig. 5b; Supplementary Figs. S12 to S14), the nuclei were drawn in random order, so that nuclei expressing the gene do not cover the others, with nuclei of zero count in grey and a color scale that ends at the 99th percentile of the non-zero values of the gene.

The comparison across states (Fig. 5c; Supplementary Fig. S11) used the states with at least 200 nuclei and a median of at least 500 unique molecular identifiers per nucleus, without the monocyte and lymphocyte supertypes of Gabitto, which left 41 states: 9 in Prater, 4 in Gabitto, 12 in Sun, and 16 in Green. For gene *g* and state *s* of a dataset, let *m_gs_* be the mean log-normalized expression over the nuclei of the state and *m_g_* the mean over the nuclei of all retained states of the dataset. The color of a dot is log_2_{(*m_gs_* +0.01)*/*(*m_g_* +0.01)}, clipped at ±2, which is a 4-fold difference from the dataset mean, and the size of a dot is the percentage of the nuclei of the state with a non-zero count of the gene. The eight HuMiNC genes shown are the examples of the three largest Gene Ontology processes of Fig. 4d, and the twelve markers are genes that the four studies report for their homeostatic, lipid-associated or disease-associated, interferon-responsive, and inflammatory states^3–6^.

### 4.12 Replicability across datasets

Seven additional datasets took no part in the nomination: Mathys 2019, Lau, Zhou, Morabito, Gazestani, Mathys 2024, and Lee^2,22–27^ (Supplementary Table S2). A donor was classified as AD by the same binary summary of neuritic plaque density where the dataset provides one and by an amyloid-*β* load of 2 or 3 in the biopsy in Gazestani, and a donor was analyzed when it had a status, every covariate of the design, and at least 20 microglia. The counts of each donor were summed into one pseudobulk sample over those of the 5,256 tested genes that the dataset measured, and the design included the covariates among sex, *APOE ε*4 carrier status, post-mortem interval, and age at death that the dataset provides, which leaves out *APOE ε*4 carrier status in Lee and post-mortem interval in Gazestani. In Zhou, the ten donors who carry the *TREM2* R62H variant were not analyzed, and in each additional dataset a gene was tested when it had at least 10 counts in at least as many donors as the smaller of the two groups. Each additional dataset was analyzed with DESeq2 alone and with CaDENCe, using the same 275 HuMiNC genes, of which each dataset measured at least 272, and the number of control factors of Eq. (3), which ranged from 0 in Morabito to 8 in Lee.

The replication of Fig. 7a was computed separately for DESeq2 alone and for CaDENCe, with the same analysis in the dataset that calls a DEG and in the additional dataset. The DEGs of each of the four datasets are the genes called at a false discovery rate of 0.05, without the HuMiNC genes, which CaDENCe does not test. A pair of a DEG and an additional dataset was counted when the additional dataset tested the gene, which requires a DESeq2 p-value for DESeq2 alone and entry into the Benjamini-Hochberg procedure for CaDENCe. The pair replicated when the unadjusted p-value of the gene in the additional dataset was below 0.05 and the gene had the direction of the DEG, where the direction is the sign of the log fold-change for DESeq2 alone and the sign of *z_g_* − *µ*(*x_g_*) for CaDENCe. The replication share of a dataset is the number of its pairs that replicated divided by the number of its pairs, and the share for the four datasets together pools their pairs, so that a gene called in two datasets contributes the pairs of both. The 95% interval of a share is the Wilson score interval^62^, which treats the pairs as independent although the pairs of one gene are not. The chance value of a pair is the share of the genes tested in the additional dataset that have a p-value below 0.05 with the direction of the DEG, and the chance share is the mean of this value over the pairs.

The 18 genes of Fig. 7b are those that CaDENCe called with the same direction in at least two of the four datasets. The rank of a gene in a dataset is the rank of its calibrated p-value among the genes that entered the Benjamini-Hochberg procedure of that dataset, and a white cell marks a gene that did not enter it. The Jaccard index of two DEG lists *A* and *B* is |*A* ∩ *B*|*/*|*A* ∪ *B*|.

### 4.13 Aging analysis

The stability of expression with age was tested in the brainSCOPE resource^31^, using the microglia of control donors from the three datasets that span a wide range of adult ages (66 donors aged 17 to 89 years). For each gene with at least 10 counts in at least 17 donors, the pseudobulk count *K* of a donor was transformed to log{(*K* + 1)*/L*}, where *L* is the total count of the donor, and dataset and sex were regressed out. A nonparametric regression of the residual on age was fitted with the R package npregfast^63^, and its residual sum of squares was compared with those of 999 refits after permuting age among the donors of each dataset. The p-value is (1 + #{permuted residual sum of squares ≤ observed})*/*100. The test was applied to the negative controls and to the genes that four or more of the eight studies reported as DEGs, and the two shares of genes with *p* ≤ 0.05 were compared with Fisher’s exact test.

### 4.14 Pathway analysis

Over-representation of Gene Ontology biological processes^64^ among the negative controls was tested with clusterProfiler^65^, for gene sets of 10 to 500 genes with Benjamini-Hochberg adjustment. The background was either the 5,256 tested genes or, for each control, five genes that are not controls and have the nearest mean expression.

### 4.15 Statistics and reproducibility

The unit of analysis was the donor in every test, and nuclei were never treated as replicates. Sample sizes were those of the published datasets: 22, 80, 340, and 428 donors in the four datasets, 13 to 90 donors in the seven additional datasets, and 66 donors in the aging analysis; no statistical method was used to predetermine sample size. DE was tested with the two-sided Wald test of DESeq2 and equivalence with two one-sided Wald tests, each followed by the Benjamini-Hochberg procedure at a false discovery rate of 0.05 within a dataset. Overlaps between gene sets were tested with one-sided hypergeometric tests and, for the stably expressed genes of Lin et al., a two-sided Fisher’s exact test; the two shares of age-associated genes with a two-sided Fisher’s exact test; and age association with a permutation test of 999 permutations. The intervals of the replication shares are 95% Wilson score intervals. Permutations of the case-control status used fixed random seeds (1 to 100), so that each permuted analysis can be regenerated.

## Code availability

The code for all analyses and figures is available at https://github.com/rita999-L/HuMiNC.git. The 275 HuMiNC genes are listed in the file csv/rita/Writeup12/Writuep12_proposed_null_set.csv of that repository.

## Data availability

All data analyzed in this study are publicly available from the original studies. Of the four datasets, Prater^4^ is available from Synapse (syn51272688), Gabitto^6^ from the Registry of Open Data on AWS (https://registry.opendata.aws/allen-sea-ad-atlas), and Green^5^ from the AD Knowledge Portal (syn31512863, within the ROSMAP study, syn3219045). The processed, de-identified data of Sun^3^ are available from the website of that study (https://compbio.mit.edu/microglia_states/), and the mapping of its donors to ROSMAP identifiers is on Synapse (syn52293417). Of the seven additional datasets, Mathys 2019^2^ is available from Synapse (syn18485175), Lau^22^ from the Gene Expression Omnibus (GEO; GSE157827), Zhou^23^ from the AD Knowledge Portal (study snRNAseqAD_TREM2, syn21125841), Morabito^24^ from the AD Knowledge Portal (syn26670419) and GEO (GSE174367), Gazestani^25^ from Zenodo (https://zenodo.org/records/8319719), Mathys 2024^26^ from Synapse (syn52293442, within the MIT ROSMAP Single-Nucleus Multiomics Study, syn52293417), and Lee^27^ from Synapse (syn52795287). The clinical and neuropathological metadata of the ROSMAP donors, who make up Sun, Green, Zhou, and the two Mathys datasets, are on Synapse (syn3157322). The brainSCOPE data^31^ are available from https://brainscope.gersteinlab.org. The data on Synapse and the AD Knowledge Portal are under controlled access, which requires a data use agreement with Sage Bionetworks or, for the ROSMAP data, with the Rush Alzheimer’s Disease Center (https://www.radc.rush.edu), whereas the data on GEO, AWS, Zenodo, and the brainSCOPE website are openly accessible. The published DEG lists are in the supplementary tables of the respective publications.

## Acknowledgements

We thank the donors and their families, and the investigators of the original studies for making their data available. We also thank Mohamad Daniel Bairakdar, Suman Jayadev, Zhaoheng Li, Shirley Mathur, Aquene Reid, and Wenjing (Tati) Zhang for helpful discussions. The results published here are in whole or in part based on data obtained from the AD Knowledge Portal (https://doi.org/10.7303/9618137 and https://doi.org/10.7303/9618239), which would not be possible without the participation of research volunteers and the contribution of data by collaborating researchers. The data of the Seattle Alzheimer’s Disease Brain Cell Atlas (SEA-AD) were generated from postmortem brain tissue obtained from the University of Washington BioRepository and Integrated Neuropathology (BRaIN) laboratory and Precision Neuropathology Core, which is supported by the NIH grants for the UW Alzheimer’s Disease Research Center (P50AG005136 and P30AG066509) and the Adult Changes in Thought Study (U01AG006781 and U19AG066567). The SEA-AD study is supported by NIA grant U19AG060909. The data of the Religious Orders Study and Rush Memory and Aging Project (ROSMAP) were provided by the Rush Alzheimer’s Disease Center, Rush University Medical Center, Chicago. Data collection was supported through funding by NIA grants P30AG10161 (ROS), R01AG15819 (ROSMAP; genomics and RNAseq), R01AG17917 (MAP), R01AG30146, R01AG36836 (RNAseq), RF1AG57473 (single nucleus RNAseq), U01AG46152 (ROSMAP AMP-AD), U01AG61356 (ROSMAP AMP-AD), P30AG072975, and the Illinois Department of Public Health (ROSMAP). The ROSMAP snRNA-seq data were generated from postmortem brain tissue provided by the ROSMAP cohort at the Rush Alzheimer’s Disease Center, in work funded by NIH grants U01AG061356, RF1AG057473, and U01AG046152 as part of the AMP-AD consortium, and by NIH grants R01AG066831 and U01AG072572. Additional phenotypic data can be requested at https://www.radc.rush.edu.

This work was supported by the National Institute on Aging of the National Institutes of Health (R01AG102612) and by a Development Project of the University of Washington Alzheimer’s Disease Research Center (P30AG066509). The funders played no role in study design, data collection, analysis and interpretation of data, or the writing of this manuscript.

## Author contributions

R.L. led the analyses and writing of the manuscript. K.E.P. contributed the microglial data and the biological interpretation. K.Z.L. conceived and supervised the study, developed the statistical methods, and helped in writing the manuscript.

## Competing interests

All authors declare no financial or non-financial competing interests.

## Supplementary Information

### S1 Additional details of snRNA-seq datasets used

Supplementary Tables S1 and S2 describe the snRNA-seq datasets analyzed in this paper, each with the publication year of its study. Supplementary Table S1 lists the four datasets from which the HuMiNC genes were nominated and to which CaDENCe was applied, together with the number of microglial states that the authors annotated. Supplementary Table S2 lists the seven additional datasets in which the replication of the DEGs was measured, in order of publication, and the three brainSCOPE datasets of control donors used in the aging analysis. Both tables report the sequencing depth of the microglia as the median number of unique molecular identifiers and the median number of genes detected per nucleus.

### S2 Additional details regarding published DEG lists

We collected the effect sizes that the eight studies of Fig. 1 reported for the genes they tested, keeping for each gene the row of the published table with the smallest p-value, and counted a gene as a DEG of a study when its adjusted p-value was at most 0.05. For each of the 28 pairs of studies, we computed the share of genes whose two effects had the same sign, both among the genes that either study reported as a DEG and among all genes that both studies reported. Supplementary Fig. S1 shows the first share below the diagonal and the second above it. Among the DEGs of either study, 24 of the 28 pairs agreed on more than half of their genes, with a median agreement of 57% (range 27% to 76%, from 228 to 1,903 genes per pair). Among all genes that both studies reported, the median agreement was 54% (range 27% to 76%). Since two unrelated lists agree on the sign of half of their genes by chance, the published studies agree on the direction of their reported changes only modestly more often than chance.

### S3 Additional investigations of HuMiNC genes

In each of the four datasets, we tested every gene for equivalence between AD and control donors with two one-sided tests (TOST) on the log fold-change and standard error of a DESeq2 fit^7^ to donor pseudobulk counts, adjusted for sex, *APOE ε*4 carrier status, post-mortem interval, and age at death. A gene was equivalent when its Benjamini-Hochberg adjusted TOST p-value was at most 0.05 at the margin *δ* = 0.1 on the natural-log scale. Supplementary Fig. S2 follows the genes through each criterion of the nomination. Of about 5,256 tested genes, 0, 62, 1,096, and 2,592 were equivalent in Prater, Gabitto, Sun, and Green (panel a). The 275 negative controls come from the 957 genes equivalent in at least two of Gabitto, Sun, and Green, of which 954 are detected in at least 5% of microglia in all four datasets and 275 were never reported as a DEG by the eight published studies (panel b). The same 275 negative controls calibrate each of the four datasets as well as the seven additional datasets.

To see how the nomination depends on the margin, we recomputed the TOST of every gene at margins *δ* from 0.025 to 0.3 in steps of 0.025, using the same DESeq2 estimates without refitting. Supplementary Fig. S3 shows the number of equivalent genes in each dataset against *δ*. No gene was equivalent in any dataset at a margin of 0.05 or less. Around the margin we used, the counts rose steeply: between *δ* = 0.075 and 0.125, the equivalent genes went from 956 to 3,643 in Green and from 0 to 562 in Gabitto, while Prater had none up to *δ* = 0.225. The 275-gene rule accordingly gave no control at *δ* = 0.075, 275 at 0.1, 785 at 0.125, and 1,271 at 0.3. The size of the control set therefore depends strongly on the margin near *δ* = 0.1.

To show what kind of genes the negative controls are, we assigned each of the 275 to at most one of six Gene Ontology biological processes of the core cellular machinery, taking the most specific process when a gene belongs to several. Of the 275, 37 fall in intracellular transport, 24 in transcription by RNA polymerase II, 22 in protein ubiquitination, 18 in chromatin organization, 14 in DNA repair, and 12 in RNA splicing, while 148 belong to none of the six. From each process we drew the four controls closest to the median expression of the process, and added *GTF2F2*, the example of the main text. Supplementary Fig. S4 shows the DESeq2 log2 fold-change of each example in each of the four datasets with its 90% confidence interval. The intervals lie almost entirely within the equivalence margin in Sun and Green, are wider in Gabitto, and are widest in Prater, the smallest dataset. The controls are therefore genes of the basic machinery that all microglia need, with an estimated change close to zero wherever a dataset is large enough to estimate it precisely.

We compared the expression of the negative controls in microglia with that of three other gene sets: the 15,204 genes measured in all four datasets, the 735 genes that at least three of the eight published studies reported as DEGs, and the stably expressed genes of Lin et al. Each gene is summarized by two quantities computed from the raw counts of each dataset’s microglial nuclei and averaged over the datasets: the percentage of nuclei in which it was detected, and its mean count in those nuclei. Supplementary Fig. S5 shows how each gene set is distributed over these two quantities. The negative controls were detected in a median of 18.7% of nuclei, against 5.2% for all genes, 41.0% for the DEGs, and 13.2% for the stably expressed genes, with a median count of 1.31 in the nuclei that detect them, against 1.11, 1.93, and 1.19. Of the 275 controls, 31 are also stably expressed genes of Lin et al. Because the negative controls are detected far more often than a typical gene, their equivalence does not come from counts too sparse to show a change. They are nevertheless expressed below the genes that studies report as DEGs.

To find the functions shared by the most equivalent genes, we ranked the 3,561 genes tested in all four datasets and detected in at least 5% of microglia in each by their total evidence of equivalence, the sum over Gabitto, Sun, and Green of − log_10_ of their TOST p-values. Prater, which has no equivalent gene, entered only through the detection criterion. We ran gene-set enrichment analysis^66^ on this ranking with the 4,407 gene sets of 10 to 500 genes from the Hallmark, Reactome, KEGG Medicus, WikiPathways, and Gene Ontology collections of MSigDB^67^. Supplementary Fig. S6 shows the 15 gene sets with the smallest p-values at each end of the ranking. At the equivalent end, 106 gene sets had an adjusted p-value below 0.05, including chromatin organization, transcription coactivator activity, and RNA splicing. At the opposite end, 98 gene sets had an adjusted p-value below 0.05, including transmembrane signaling receptor activity, TNF-*α* signaling via NF-*κ*B, and the inflammatory and interferon-*γ* responses. Equivalence therefore concentrates in nuclear functions such as transcription, splicing, and chromatin organization, and avoids inflammatory and receptor-signaling genes. Because a gene whose change is estimated more precisely receives a smaller TOST p-value, this ranking reflects precision as well as biology.

To compare the negative controls with a canonical list of housekeeping genes, we tested 5,240 MSigDB gene sets of 10 to 500 genes for over-representation (one-sided hypergeometric test) among the 275 controls and, separately, among the housekeeping genes of Lin et al.^18^ in the same background of 3,561 genes. Supplementary Fig. S7 plots the two − log_10_ p-values of every gene set against each other. No gene set was over-represented among the negative controls after the Benjamini-Hochberg correction (smallest adjusted p-value 0.077). The 25 sets with the smallest p-values for the controls concern mainly protein modification, ubiquitination, and microtubules. The two p-values were only weakly correlated across gene sets (Spearman correlation 0.22). The housekeeping genes were most over-represented among the MYC targets (*p* = 7.9 × 10*^−^*^1^^4^). Only 29 of the 275 controls are housekeeping genes of Lin et al., close to the 24.8 expected by chance (*p* = 0.21). The negative controls are therefore not a housekeeping list under another name: they are selected by evidence of no change in AD, not by stable expression across tissues.

### S4 Additional analyses relating HuMiNC genes to aging

To test whether the negative controls change with age, we used the microglia of control donors in brainSCOPE^31^, a single-nucleus resource of the prefrontal cortex whose datasets span ages from childhood to 89 years. We kept donors recorded as controls who contributed at least 20 microglia, which gave 134 donor samples in 11 datasets (Supplementary Fig. S8). Because the test removes the differences between datasets and permutes age only among the donors of the same dataset, it measures the change with age within each dataset. We therefore chose the three datasets whose donors spread over a wide range of adult ages, with 17 to 28 donors each and an age range of 48 to 72 years each. The other eight datasets have few donors or ages concentrated in a narrow or young range: IsoHuB, DevBrain, Ma-Sestan, and MultiomeBrain have 4 or 5 donors each, the 10 donors of LIBD and the 9 of PTSDBrainomics were 33 to 62 years old, the 9 donors of Velmeshev were 6 to 22, and 19 of the 23 donors of UCLA-ASD were younger than 40. The age analysis uses the 66 donors of three of these datasets, CMC, SZBDMulti-Seq, and Girgenti-multiome, who were 17 to 89 years old at death. The seven donors recorded as 89 or older were set to 89. Together these three datasets cover adult life from 17 to 89 years, which lets the analysis estimate a gene’s change with age across the whole adult range.

For each gene, we computed its expression in each donor as the log of its microglial count plus one over the donor’s total count, removed the differences between datasets and between sexes by linear regression, and fitted a smooth curve of the residuals against age at death with a local cubic kernel smoother (npregfast^63^). We kept genes with at least 10 counts in at least 17 donors, the size of the smallest dataset. The p-value of a gene is one plus the number of 999 permutations of age within each dataset whose curve fits at least as well as the observed curve by residual sum of squares, divided by 100, so the smallest possible p-value is 0.01. Supplementary Fig. S9 shows four example genes from each of three sets. The negative controls shown, whose p-values are closest to the controls’ median of 0.55, have nearly flat curves. The aging genes and the DEGs shown have the smallest p-values in their sets, with all four DEGs at the minimum of 0.01. Among these, *CECR2* declines steadily after about age 45, whereas several other curves, such as those of *LINC02057* and *ZC3HAV1*, owe much of their shape to the few donors younger than 30. A small p-value in this test can therefore come from a few young donors as well as from a steady trend.

We applied the same test to every negative control, published DEG, and aging gene that passed the count filter. The DEGs are the 292 tested genes among the 309 that at least four of the eight published studies reported. The aging genes are the 30 microglial genes that brainSCOPE found to differ between donors older and younger than 70 years (adjusted p-value below 0.05). Supplementary Fig. S10 shows the distribution of the p-values in each set. The p-values of the 250 negative controls tested showed no excess at small values, with 4.0% at or below 0.05, against 11.3% of the DEGs (Fisher’s exact test, *p* = 0.002) and 13.3% of the aging genes. The aging genes serve as a positive control rather than an independent replication, because brainSCOPE found them in partly the same donors. The negative controls therefore change with age no more often than genes unrelated to age would, whereas the genes that studies report as AD DEGs do so more than twice as often.

### S5 HuMiNC genes across microglial states

Fig. 5 shows the HuMiNC genes across the microglial states of Sun and across selected states of all four datasets. The figures of this section extend it to every state and to the UMAPs of the other three datasets, with each dataset keeping the states and the names of its own authors (Supplementary Table S1; Methods). Supplementary Fig. S11 shows the eight HuMiNC genes and the twelve state markers of Fig. 5c in all 41 states with at least 200 nuclei and a median of at least 500 unique molecular identifiers per nucleus. Supplementary Figs. S12, S13, and S14 show, for Prater, Gabitto, and Green, the UMAP colored by state and by the six genes of Fig. 5b.

### S6 Additional results for DEGs associated with Alzheimer’s disease after calibrating with CaDENCe

The calibration described in Methods adds control factors estimated from the 275 negative controls to each dataset’s DESeq2 design (2, 8, 8, and 8 factors in Prater, Gabitto, Sun, and Green) and tests every other gene against a null fitted to the controls’ z-scores as a function of expression. Supplementary Fig. S15 shows the z-scores of all genes against expression together with this fitted null. At the median tested gene, the null standard deviation was 0.61, 0.85, 1.19, and 1.19, with a null mean between −0.24 and 1.09 across the four datasets. CaDENCe called 20, 6, 40, and 49 DEGs, of which 5, 6, 22, and 27 had higher expression in AD. *PTPRG* was the DEG farthest from the fitted null in every dataset (z-scores 7.13, 4.27, 11.53, and 14.06). The fitted null therefore departs from the standard normal that DESeq2 alone assumes, narrower in Gabitto and Prater and wider in Sun and Green.

CaDENCe does more than rescale the p-values of DESeq2 alone, because the control factors change the z-scores and the fitted null changes the threshold that each z-score must pass. Supplementary Fig. S16 compares, for every gene that is not a control and has both p-values, the p-value of DESeq2 alone with the calibrated p-value. The Spearman correlation of the two was 0.39, 0.20, 0.73, and 0.67 in Prater, Gabitto, Sun, and Green, below the value of 1 that a rescaling preserving the order of the genes would give. Among these genes, 2, 3, 12, and 39 were DEGs of both analyses, 2, 234, 14, and 182 were DEGs of DESeq2 alone only, and 18, 3, 28, and 10 were DEGs of CaDENCe only. DESeq2 alone called 106 genes in Gabitto and 66 in Green that are not controls and that no published study reported as a DEG, against none for CaDENCe in either dataset. *PTPRG* had the smallest p-value of both analyses in every dataset.

We then asked how often a DEG called in one of the four datasets is found again in other datasets. For each DEG, called by DESeq2 alone with the Benjamini-Hochberg procedure or by CaDENCe, we counted it as replicated in another dataset when its p-value there was below 0.05 with the same direction, using the same analysis in both datasets. The other datasets were the remaining three of the four datasets and all seven additional datasets, to each of which CaDENCe could be applied. Supplementary Fig. S17 shows the share of (gene, dataset) pairs that replicated, together with the share that a random gene of the other dataset would reach. In the other three of the four datasets, the pairs of the 557 DEGs of DESeq2 alone replicated in 31% of cases (6.5% by chance) and those of the 93 DEGs of CaDENCe in 42% (7.3% by chance). In the additional datasets, the corresponding shares were 10% (2.8% by chance) and 34% (8.5% by chance). Mathys 2024 shares 46 of its 48 donors with Sun, so that a replication there partly repeats the same donors. Without that dataset, the shares in the additional datasets were 10% (3.0% by chance) and 28% (5.5% by chance). A DEG called by CaDENCe is therefore about three times as likely as one of DESeq2 alone to be found again in an additional dataset, although the comparison sets a list of 93 genes against one of 557.

Finally, we calibrated the seven additional datasets, which took no part in nominating the controls, with the same 275 controls, of which each dataset measured at least 272. As in the four datasets, we summed the microglial counts of each donor into one pseudobulk sample, restricted them to the 5,256 tested genes. CaDENCe called 47 genes in Lee, 19 in Zhou, 277 in Mathys 2024, and none in Gazestani, Lau, Mathys 2019, and Morabito. Two of the four datasets without a call had little power: in Mathys 2019, only 93 genes passed the filter on mean count over the nuclei with a non-zero count, and Morabito had only 2 control donors among the 13 with complete covariates. Supplementary Fig. S18 shows the status in each additional dataset of the 18 genes that CaDENCe calls with the same direction in at least two of the four datasets. Lee called 7 of them, all with higher expression in AD as in the four datasets: *PTPRG*, *MYO1E*, *TPRG1*, *DPYD*, *GAS7*, *ARID5B*, and *PRKCE*. Mathys 2024 called 12 of them, each in the direction of the four datasets. No additional dataset called any of the 18 in the opposite direction. The 277 calls in Mathys 2024 point to a fitted null that is too narrow, since DESeq2 alone called one gene there while 44% of the tested genes had a calibrated p-value below 0.05. The genes that the four datasets share therefore recur, in the same direction, in Lee.

---

**Supplementary Fig. S1.**
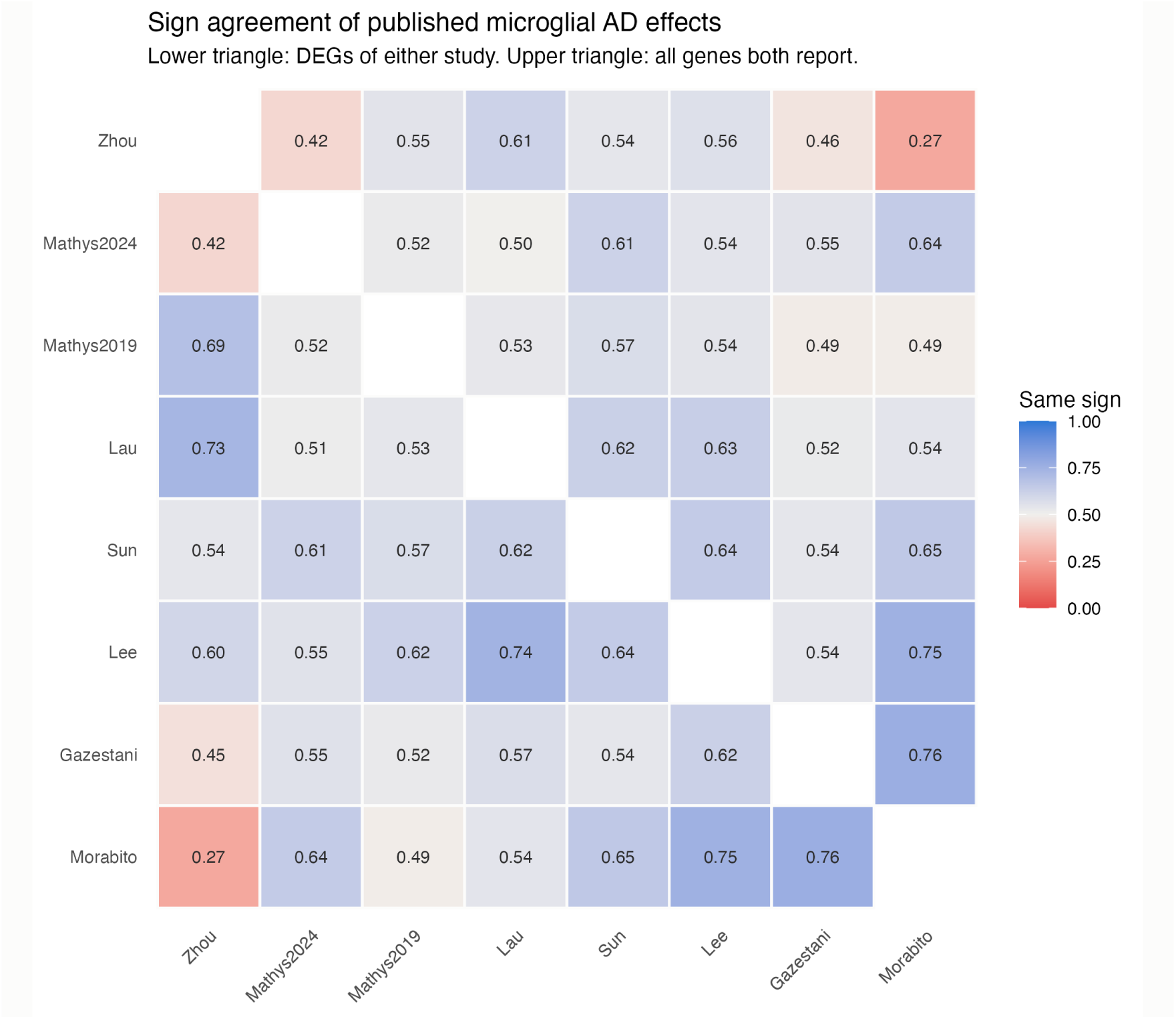
Sign agreement of the effect sizes published by the eight studies of Fig. 1, for each pair of studies. Cells below the diagonal are computed on the genes that either study of the pair reported as a DEG. Cells above the diagonal are computed on all genes that both studies reported. Each cell prints the share of these genes whose two effects have the same sign. The color runs from red at 0 through grey at 0.5, the share expected by chance, to blue at 1.

**Supplementary Fig. S2.**
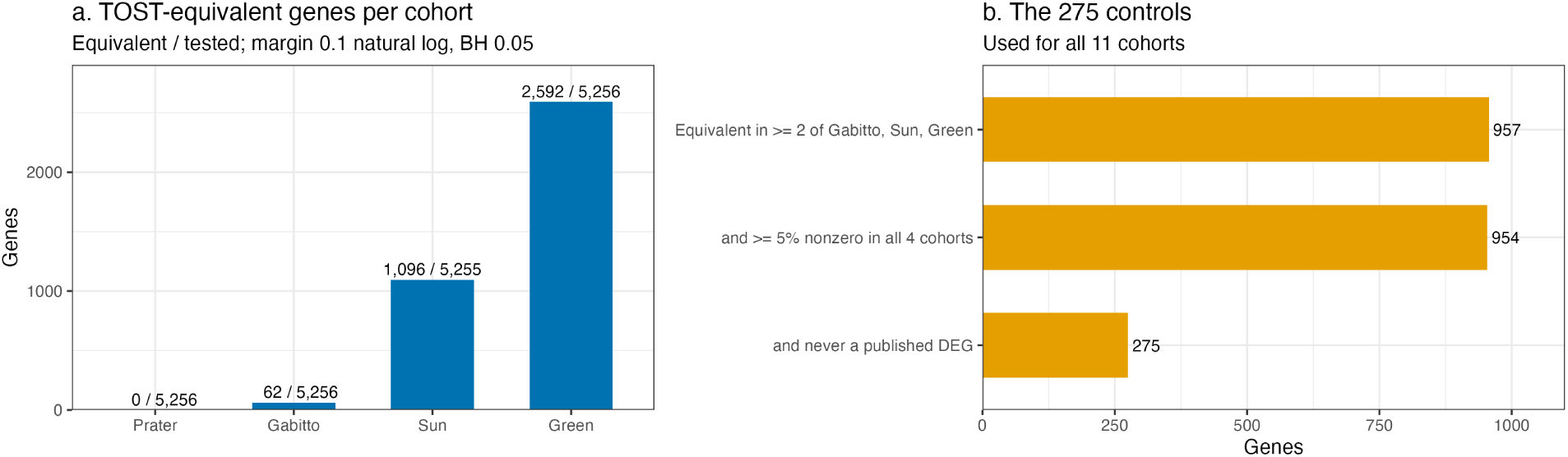
Numbers of genes that meet each nomination criterion. (a) Genes equivalent between AD and control donors in each dataset, labeled as equivalent over tested genes (TOST margin 0.1 on the natural-log scale, Benjamini-Hochberg adjusted p-value at most 0.05). (b) The 275 negative controls, where each bar keeps the genes of the bar above it that meet one more criterion.

**Supplementary Fig. S3.**
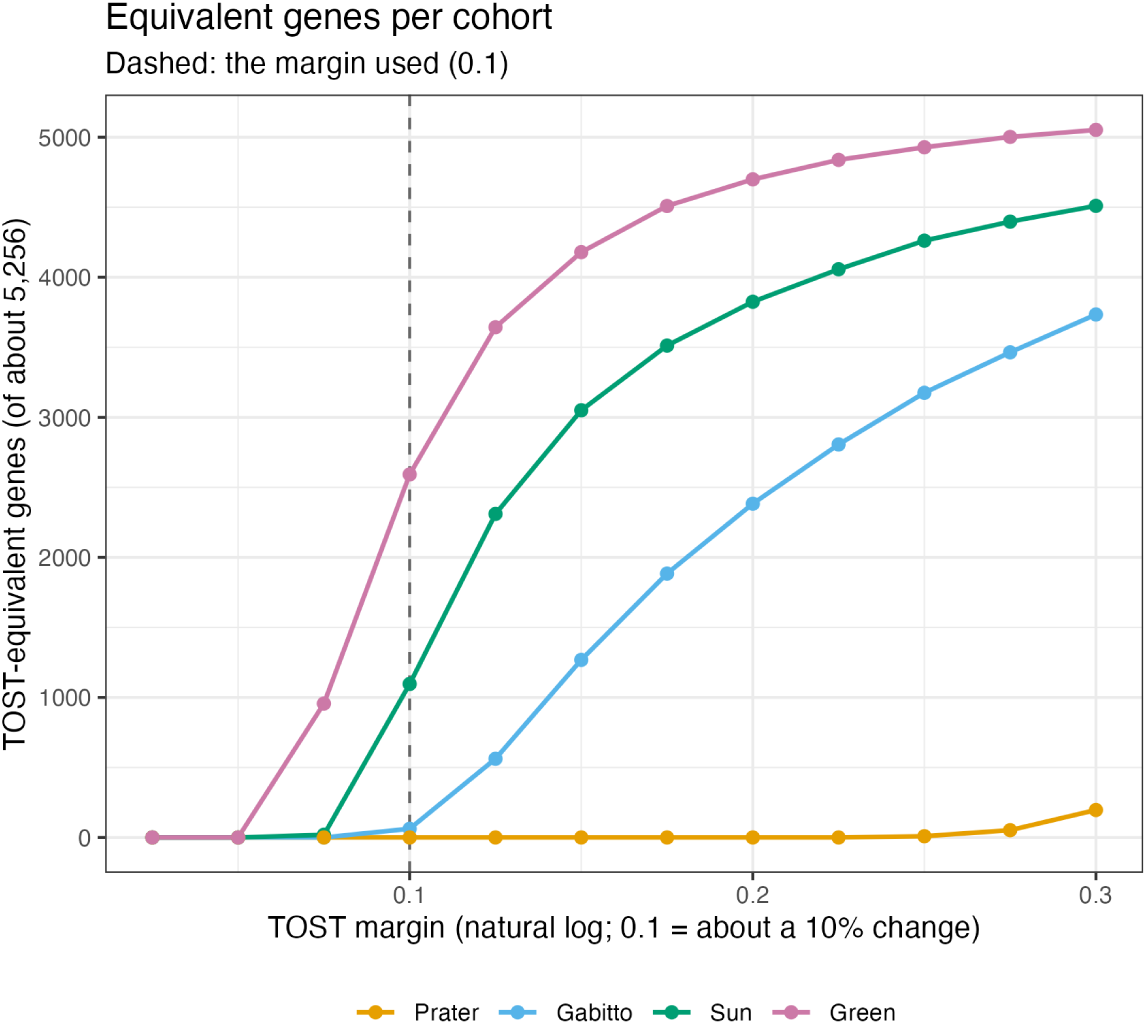
Number of genes equivalent between AD and control donors in each of the four datasets (color) at margins *δ* from 0.025 to 0.3 on the natural-log scale, in steps of 0.025, out of about 5,256 tested genes. Equivalence is called at a Benjamini-Hochberg adjusted TOST p-value of at most 0.05 at every margin. The dashed line marks *δ* = 0.1 (0.144 on the log2 scale), the margin used for nomination.

**Supplementary Fig. S4.**
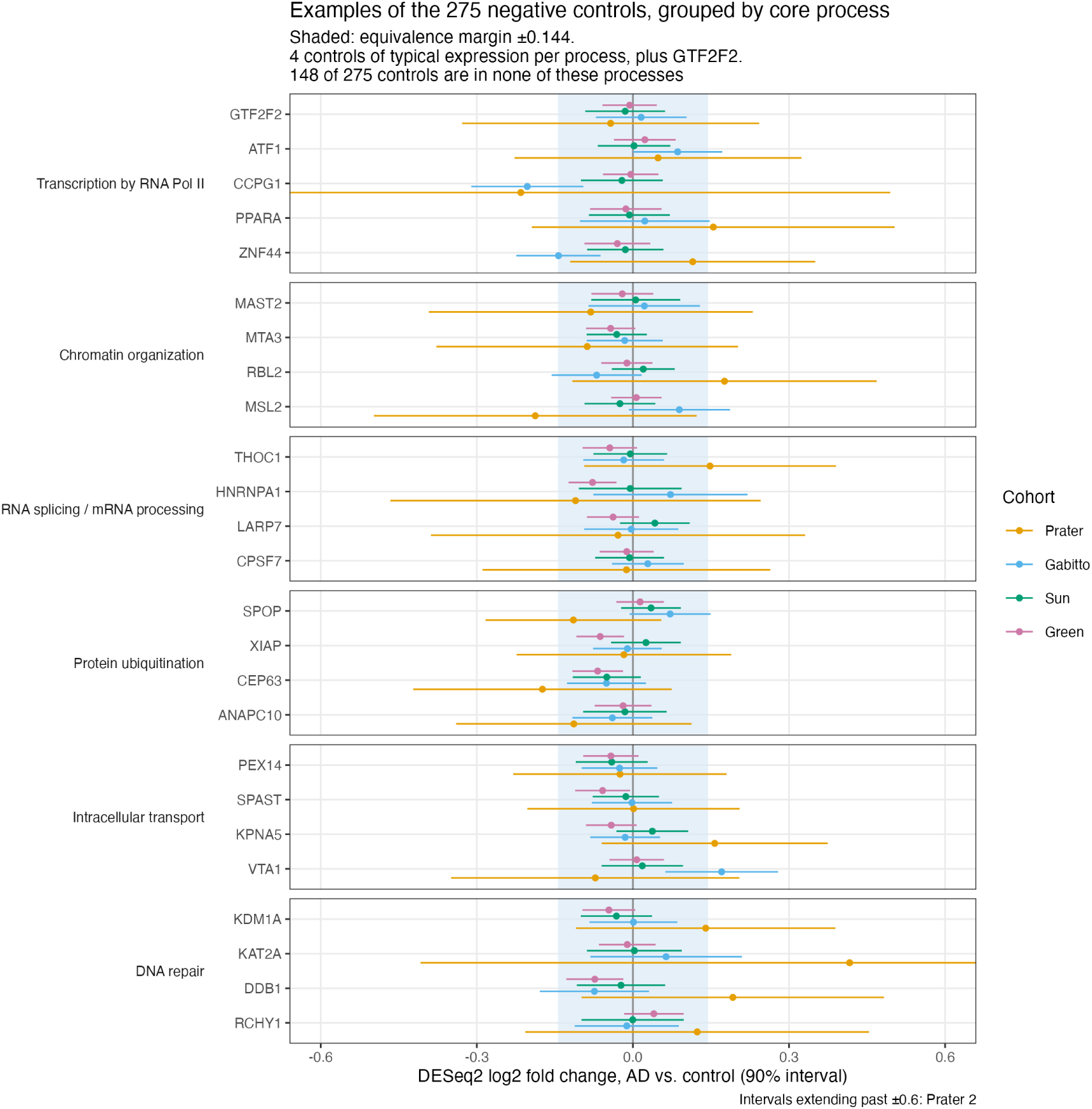
Examples of the 275 negative controls in six Gene Ontology biological processes (labeled on the left): four controls of typical expression per process, plus *GTF2F2*. Each point is the DESeq2 log2 fold-change between AD and control donors in one of the four datasets (color), with a horizontal bar for its 90% confidence interval. The shaded band marks the equivalence margin of ±0.144 on the log2 scale (0.1 on the natural-log scale) around the vertical line at zero. The note below the plot counts the intervals that extend beyond the x-axis limits of ±0.6.

**Supplementary Fig. S5.**
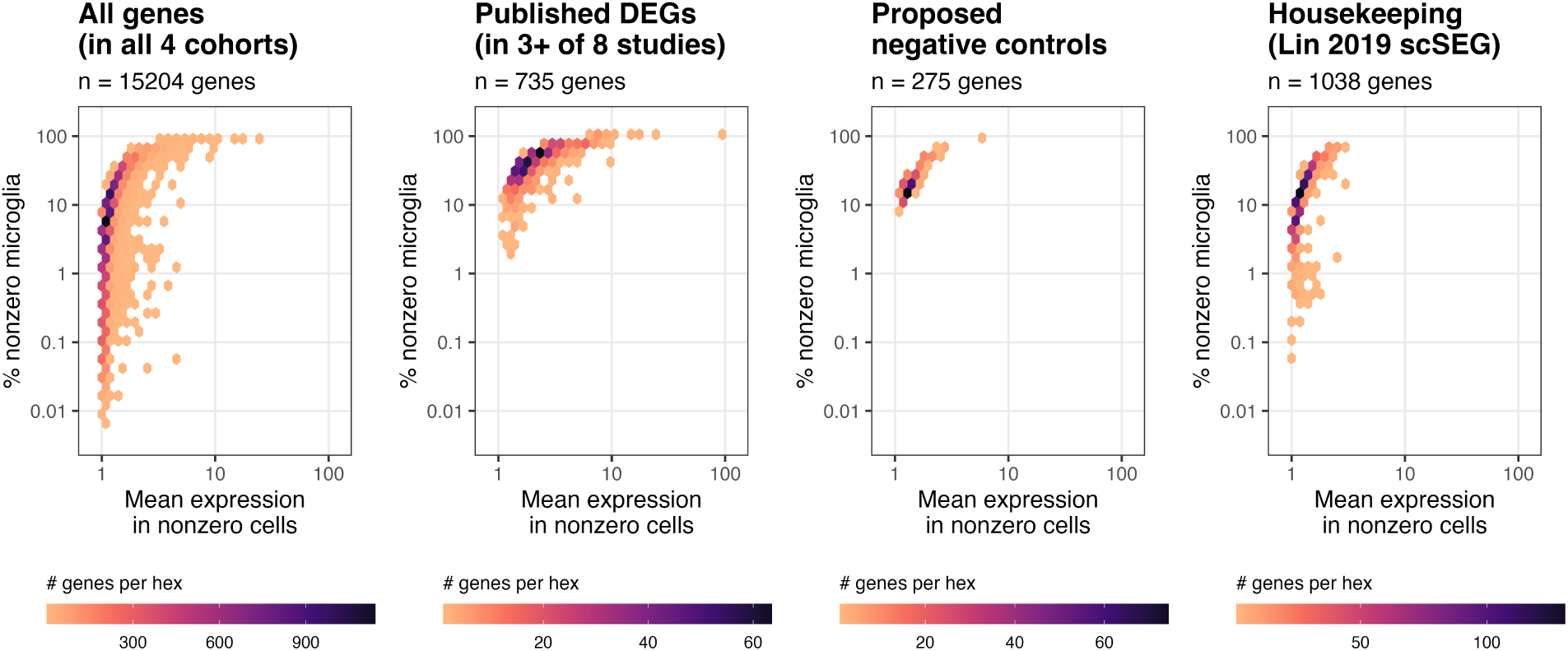
Distribution of four gene sets over two expression summaries of microglial nuclei, from left to right: the 15,204 genes measured in all four datasets, the 735 genes that at least three of the eight published studies reported as DEGs, the 275 negative controls, and the stably expressed genes of Lin et al. (1,038 of 1,076 detected in at least one dataset). Each gene is placed by its mean count in the nuclei where it is detected (x-axis) and the percentage of nuclei in which it is detected (y-axis), each averaged over the datasets in which the gene is detected and shown on a log10 scale. Darker hexagons hold more genes, on a color scale specific to each panel. The number of genes plotted is given above each panel.

**Supplementary Fig. S6.**
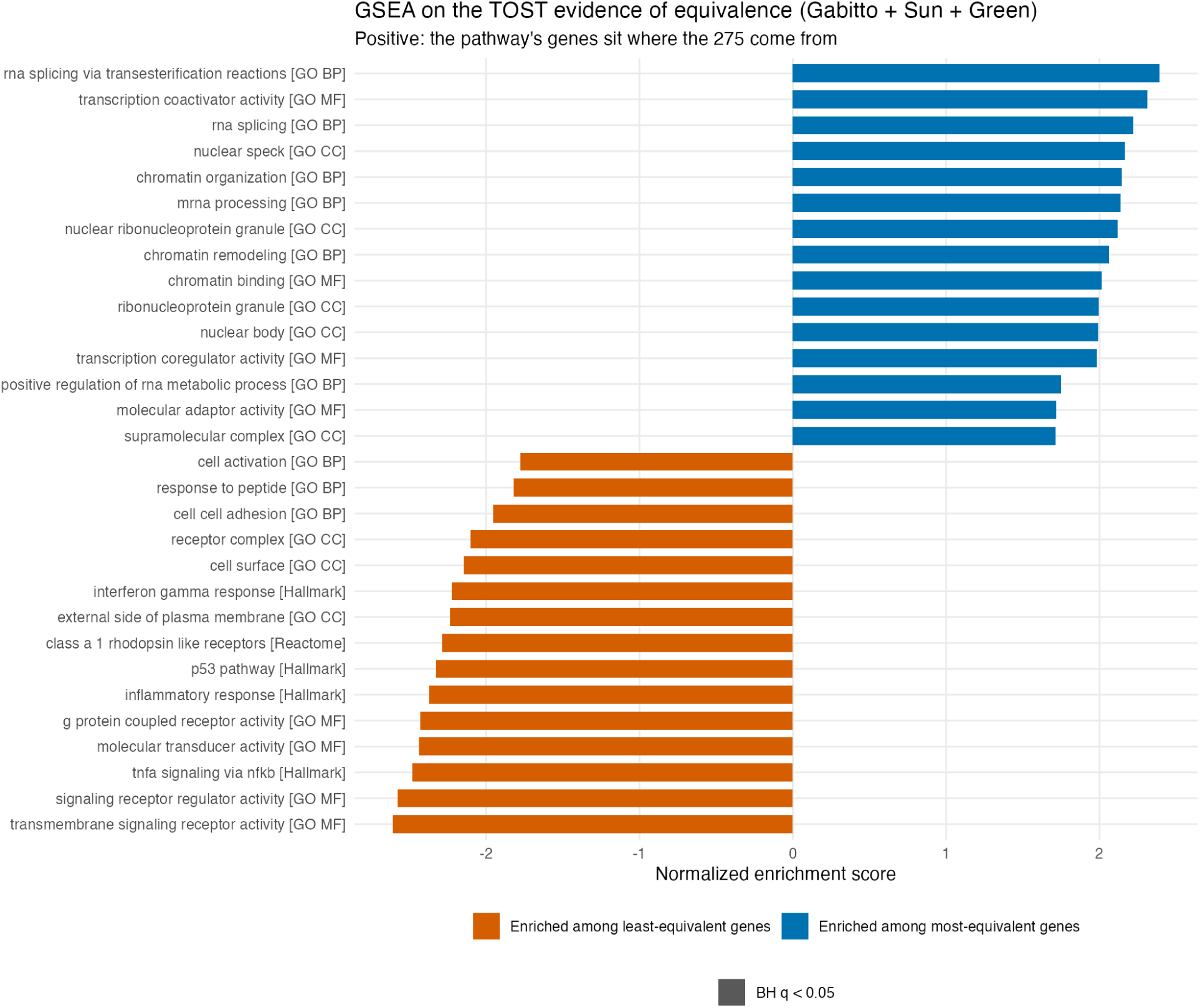
Gene-set enrichment analysis of the 3,561 genes ranked by their evidence of equivalence in Gabitto, Sun, and Green, showing the 15 gene sets with the smallest p-values at each end of the ranking. Bars give the normalized enrichment score. Bar color gives the end of the ranking: blue for sets enriched among the most equivalent genes, orange for sets enriched among the least equivalent genes. The bracket after each name gives its collection (GO BP, biological process; GO CC, cellular component; GO MF, molecular function; Hallmark; Reactome). All 30 sets shown have a Benjamini-Hochberg adjusted p-value below 0.05.

**Supplementary Fig. S7.**
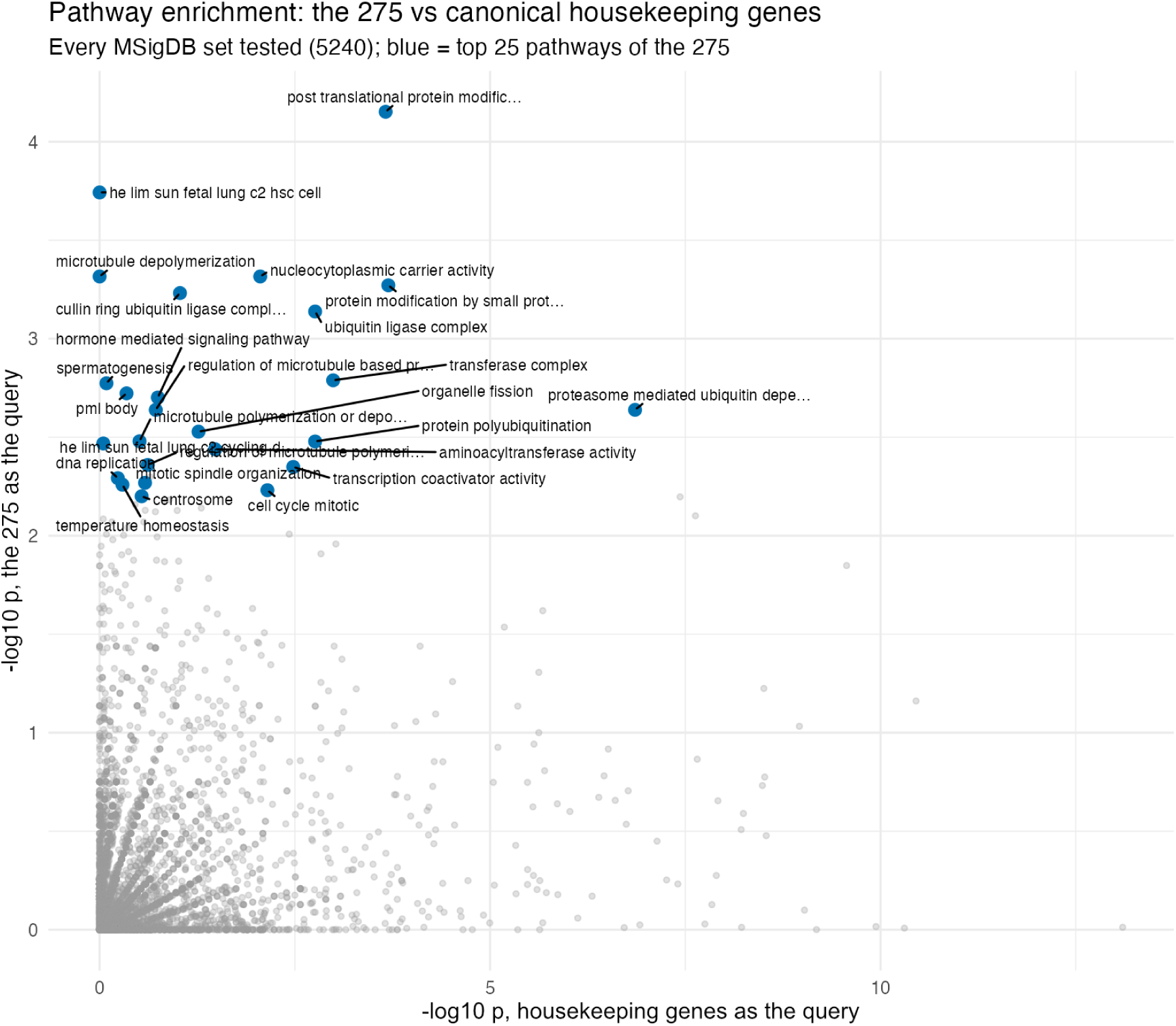
Each point is one of 5,240 MSigDB gene sets of 10 to 500 genes. The axes give — log_10_ of the one-sided hypergeometric p-value for over-representation of the set among the 321 housekeeping genes from Lin et al. (x-axis) and among the 275 negative controls (y-axis), both against a background of 3,561 genes. Blue labeled points are the 25 sets with the smallest p-values for the controls among the sets that contain at least five controls, counting sets with the same controls once.

**Supplementary Fig. S8.**
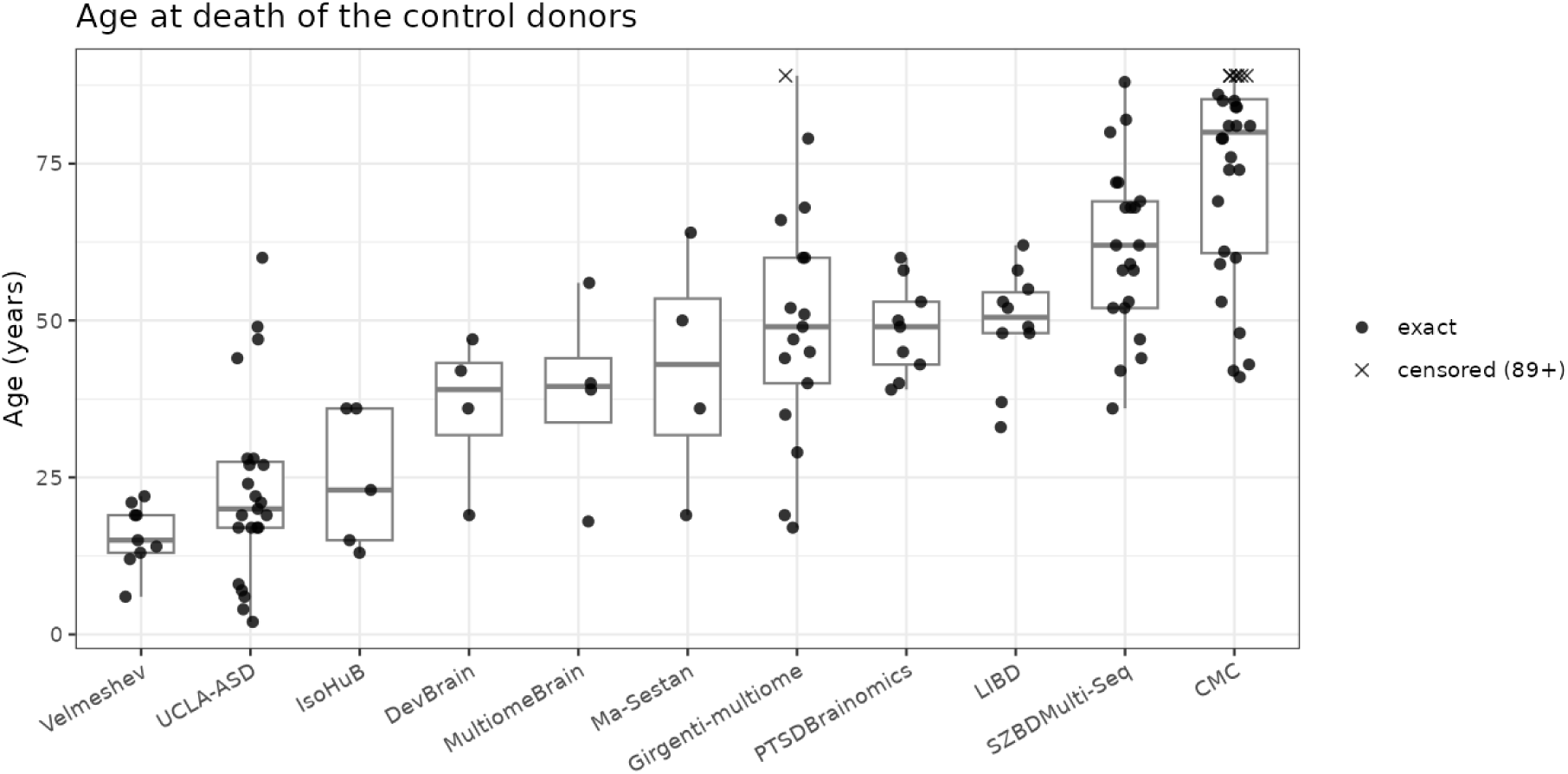
Age at death of the brainSCOPE control donors with at least 20 microglia in each of 11 datasets, ordered by median age. Each point is one donor, jittered horizontally. Crosses mark ages recorded as 89 years or older, plotted at 89. Boxes span the quartiles of each dataset, with the median as a line.

**Supplementary Fig. S9.**
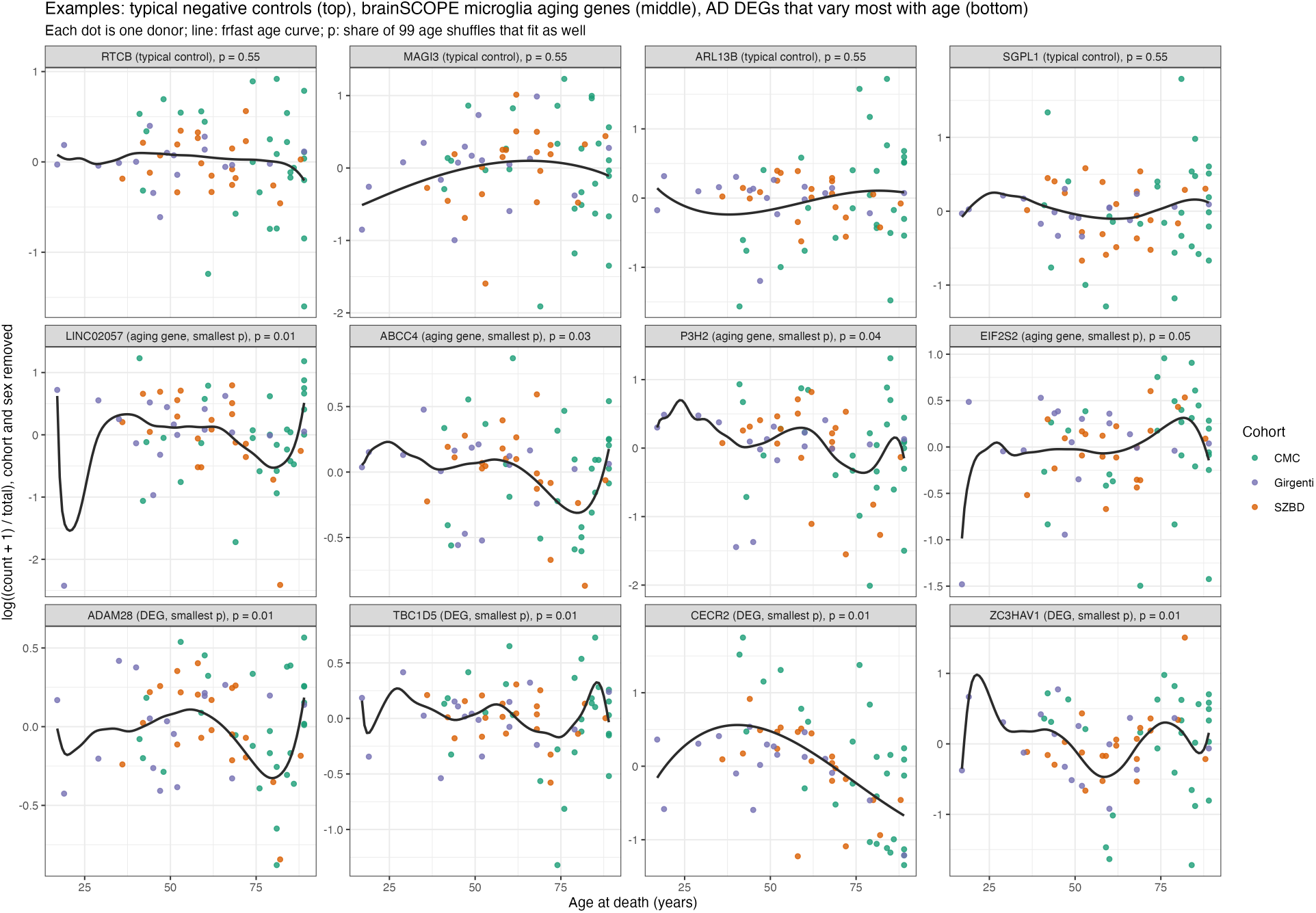
Expression against age at death for four example genes in each row: negative controls with typical age p-values (top), brainSCOPE microglial aging genes with the smallest p-values (middle), and published AD DEGs with the smallest p-values (bottom). Expression is log((count + 1)*/*total) in each donor’s microglia, with dataset and sex regressed out, on a y-axis specific to each panel. Each point is one of the 66 donors, colored by dataset, around the fitted age curve in black. Each panel title gives the gene, its role, and its age-permutation p-value. *ABCC4* and *P3H2* in the middle row are also published DEGs.

**Supplementary Fig. S10.**
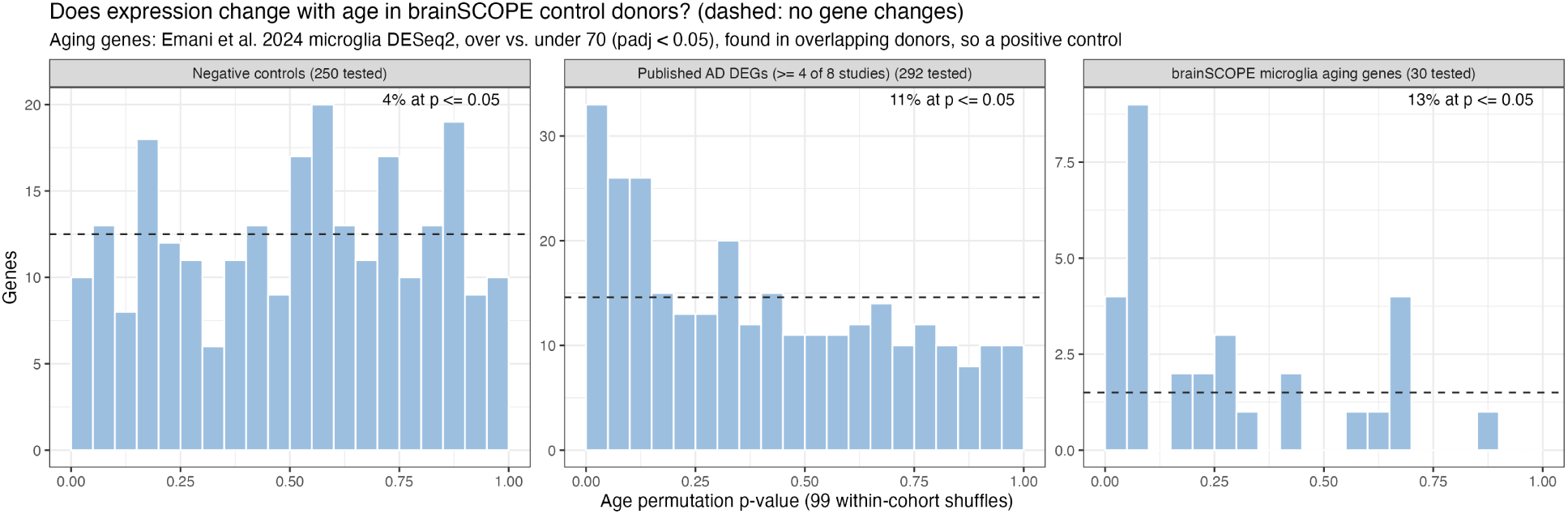
Histograms of age-permutation p-values for the negative controls (left), the published AD DEGs reported by at least four of the eight studies (middle), and the brainSCOPE microglial aging genes (right). Each panel title gives the number of genes tested. Each p-value comes from 999 permutations of age within each dataset and is at least 0.01. Bars count the genes in bins of width 0.05. The dashed line marks the number of genes expected in each bin when no gene changes with age. The percentage in the corner of each panel is the share of genes with a p-value of at most 0.05.

**Supplementary Fig. S11.**
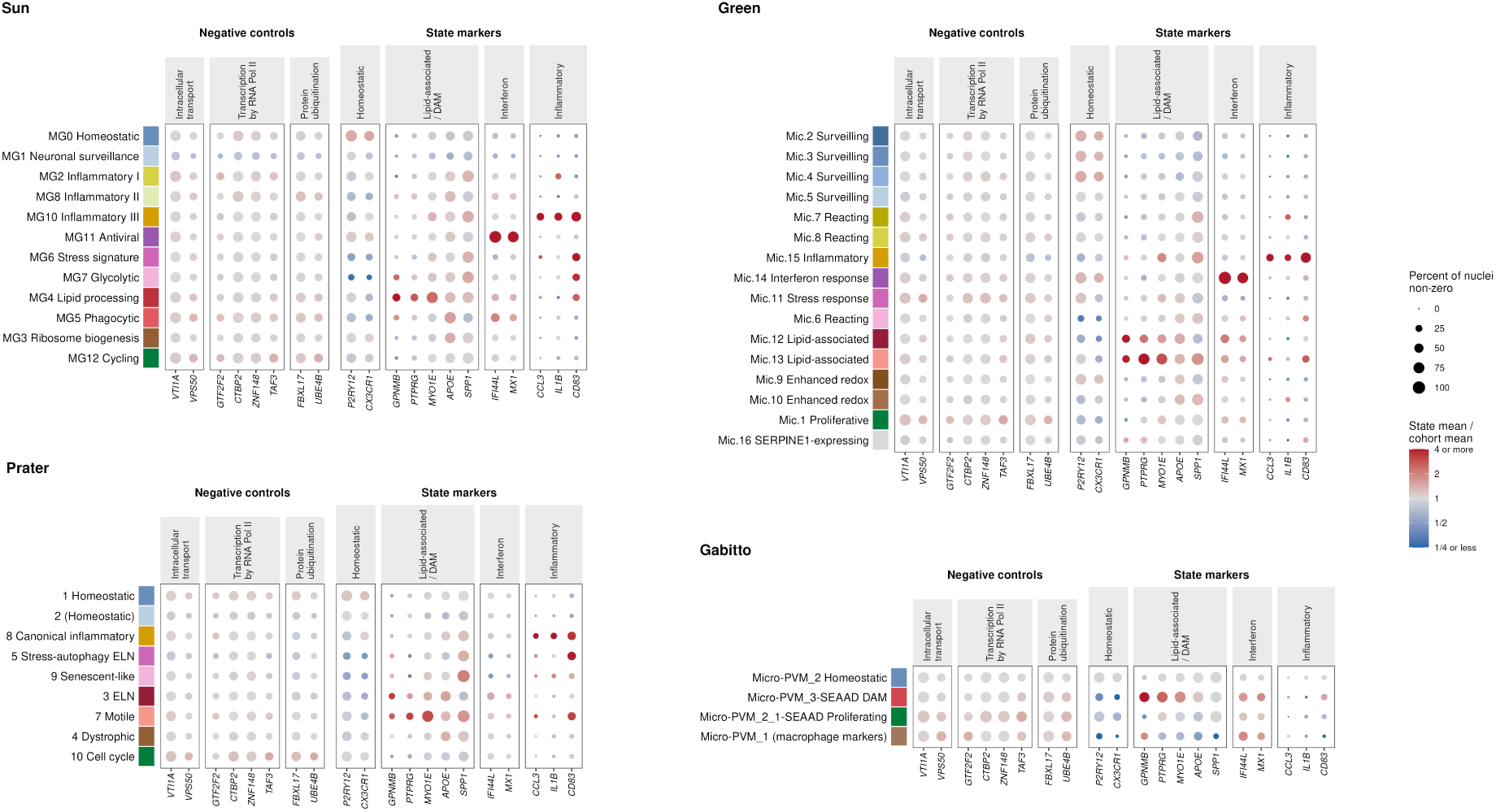
Eight HuMiNC genes (negative controls) and twelve state markers in every author-annotated microglial state of the four datasets with at least 200 nuclei and a median of at least 500 unique molecular identifiers per nucleus (41 states). Rows are states, with the color of each state beside its name, and columns are genes, grouped by cellular process for the HuMiNC genes and by the state they mark for the markers. The size of a dot is the percentage of the nuclei of the state with a non-zero count. The color of a dot is the ratio of the mean log-normalized expression of the gene in the state to its mean over all microglia of the dataset, clipped at 4-fold in either direction. A state name in parentheses is ours, for a state that the authors left unnamed. DAM, disease-associated microglia; ELN, endolysosomal network; Pol II, RNA polymerase II.

**Supplementary Fig. S12.**
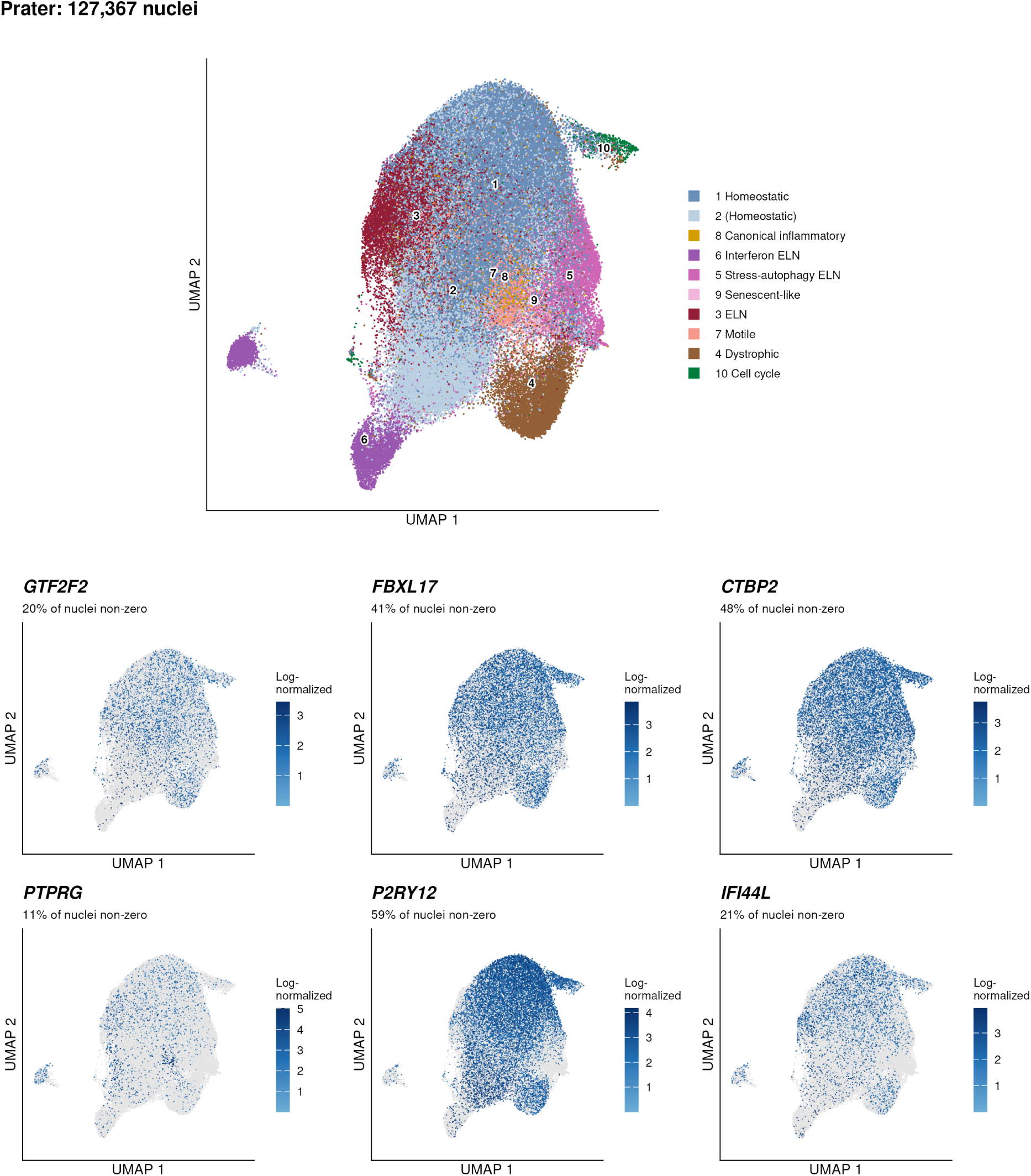
Microglial states and example genes in Prater (127,367 nuclei). Top: UMAP colored by the ten clusters of the authors^4^, each labeled by its number. Bottom: the same UMAP colored by the log-normalized expression of three HuMiNC genes (*GTF2F2*, *FBXL17*, *CTBP2*) and three state markers (*PTPRG*, *P2RY12*, *IFI44L*), with nuclei of zero count in grey and the percentage of nuclei with a non-zero count below each gene name. The color scale of each gene ends at the 99th percentile of its non-zero values. Cluster 6, which lies apart from the other clusters, has a median of 277 unique molecular identifiers per nucleus and is not in Supplementary Fig. S11. ELN, endolysosomal network.

**Supplementary Fig. S13.**
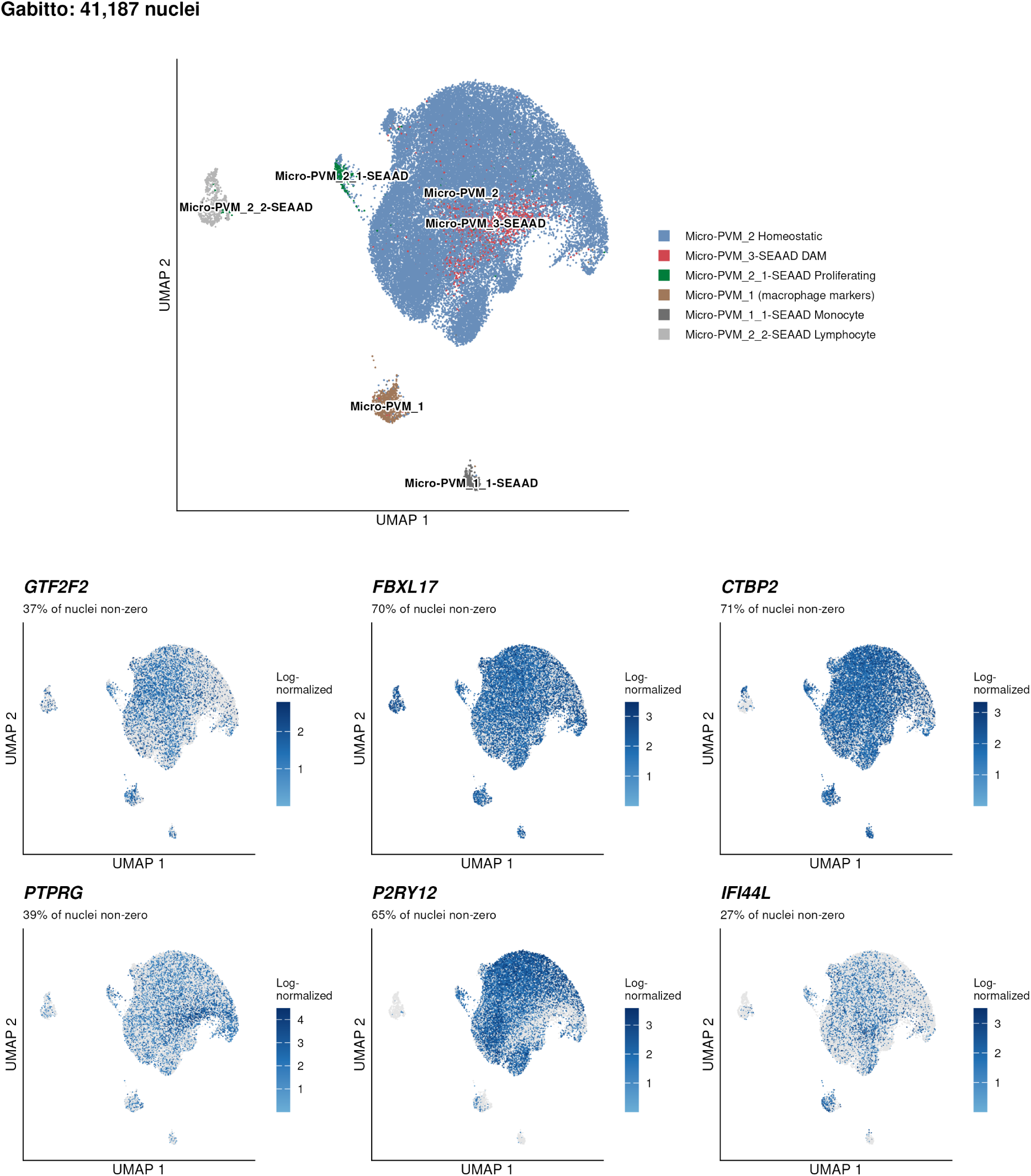
Microglial states and example genes in Gabitto (41,187 nuclei). Top: UMAP colored by the supertypes of the Micro-PVM class of SEA-AD^6^. Bottom: the same UMAP colored by the log-normalized expression of the six genes of Supplementary Fig. S12, drawn in the same way. The monocyte and lymphocyte supertypes, in grey in the top panel, are not in Supplementary Fig. S11. DAM, disease-associated microglia; Micro-PVM, microglia and perivascular macrophages.

**Supplementary Fig. S14.**
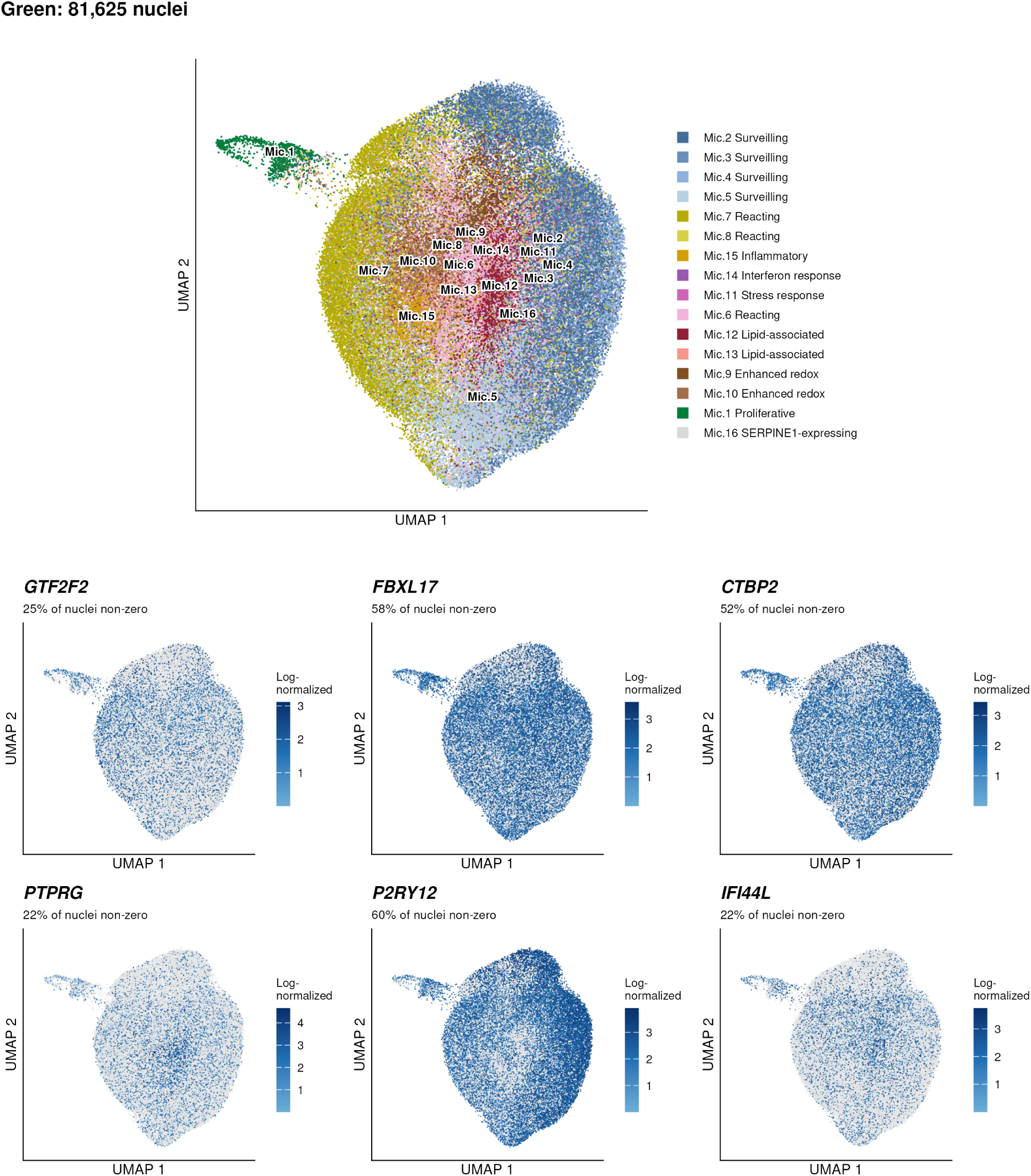
Microglial states and example genes in Green (81,625 nuclei). Top: UMAP colored by the sixteen subpopulations of the authors^5^. Bottom: the same UMAP colored by the log-normalized expression of the six genes of Supplementary Fig. S12, drawn in the same way.

**Supplementary Fig. S15.**
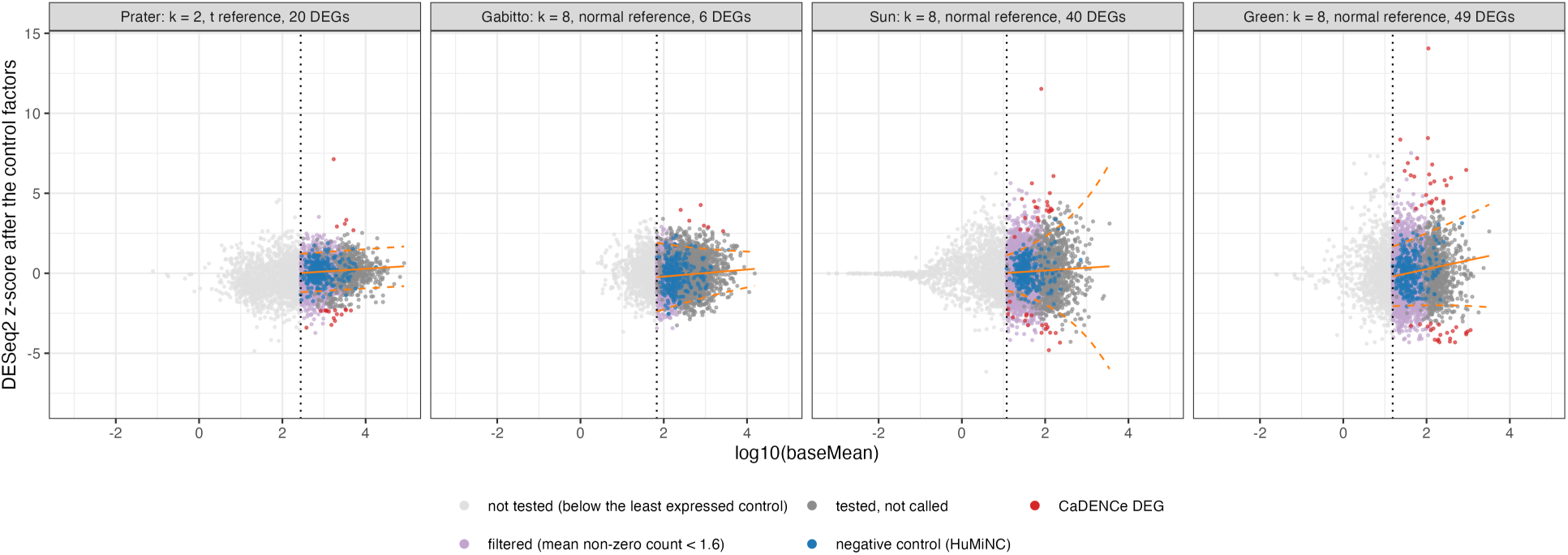
The fitted null of the calibration (CaDENCe) in each of the four datasets. Each point is a gene, placed by log10 of its DESeq2 mean normalized count (x-axis) and its DESeq2 z-score after the control factors were added (y-axis). Colors mark five types of genes: blue for the 275 negative controls (HuMiNC), red for the DEGs, dark grey for the other genes that entered the Benjamini-Hochberg procedure, purple for the genes tested but left out of the procedure because their mean count over the nuclei with a non-zero count is below 1.6, and light grey for the genes below the least expressed control, which are not tested. The solid orange line marks the null mean, with dashed orange lines at the mean plus or minus two null standard deviations, from the least expressed control (dotted vertical line) upward. Each panel title includes the number of control factors, the reference distribution, and the number of DEGs called. A gene on a dashed line has a calibrated p-value of 0.046 before the Benjamini-Hochberg procedure, or of 0.065 in Prater, whose reference is a t distribution with 14 degrees of freedom.

**Supplementary Fig. S16.**
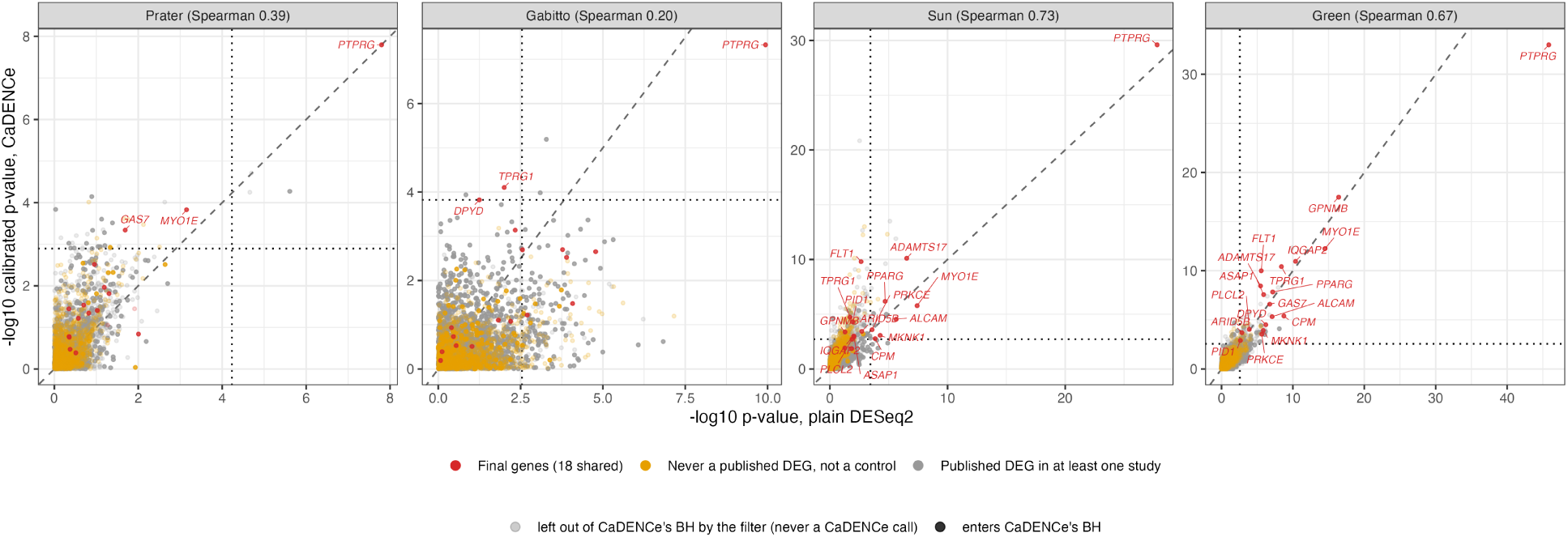
P-values of DESeq2 alone (x-axis) and calibrated p-values (y-axis), both on the — log_10_ scale, in each of the four datasets. Each point is a gene that is not one of the 275 negative controls and is expressed at least as highly as the least expressed control, so that it has both p-values. Colors mark three types of genes: red for the 18 genes that CaDENCe calls with the same direction in at least two of the four datasets, labeled where CaDENCe calls them in that dataset; orange for the genes that are not controls and that no published study reported as a DEG; and grey for the genes that at least one published study reported as a DEG. Faint points are the genes left out of the Benjamini-Hochberg procedure of CaDENCe by the filter on mean count over the nuclei with a non-zero count, so none of them is a DEG of CaDENCe, even above its cutoff. The dashed line marks equal p-values, and the dotted lines mark the cutoff of each analysis, the largest p-value that it calls at a Benjamini-Hochberg level of 0.05. Each panel title gives the Spearman correlation of the two p-values.

**Supplementary Fig. S17.**
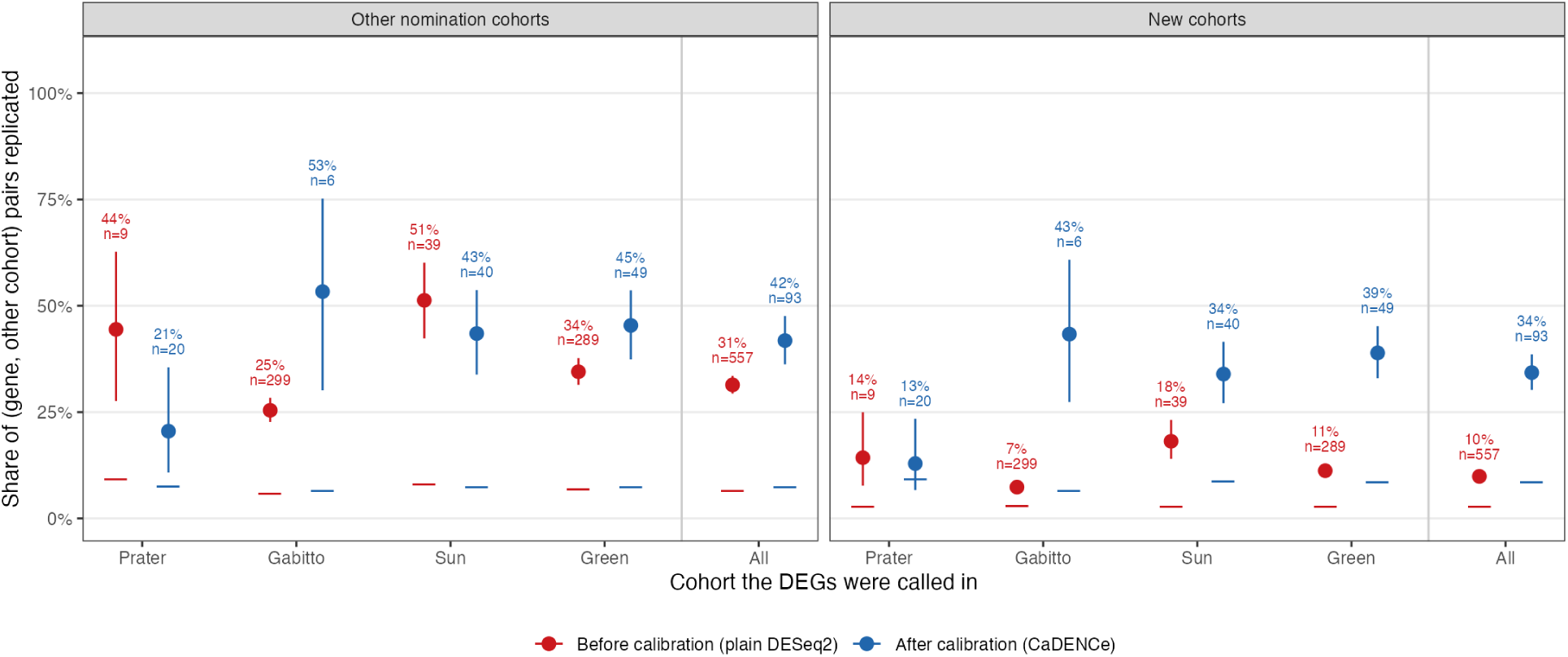
Replication of the DEGs of DESeq2 alone (red) and of CaDENCe (blue), by the dataset in which they were called (x-axis, where All combines the DEGs of all four), in the other three of the four datasets (left) and in the seven additional datasets (right). A (gene, other dataset) pair replicates when the gene has a p-value below 0.05 in the same direction in the other dataset. Each point is the share of pairs that replicate, with a vertical bar for its 95% Wilson interval and a horizontal dash for the share expected by chance. The label above each point gives the share and n, the number of distinct genes called.

**Supplementary Fig. S18.**
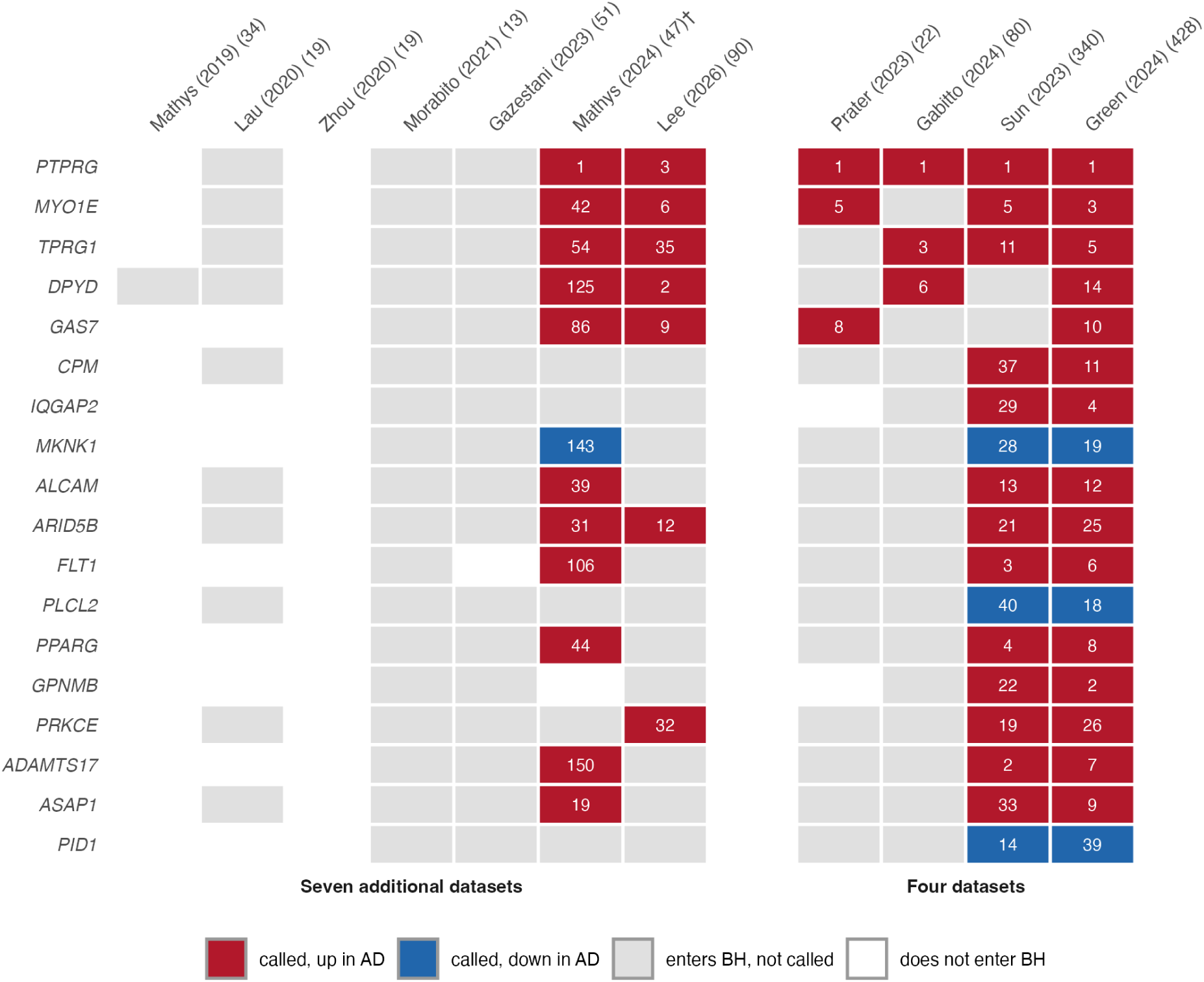
Status of the 18 genes that CaDENCe calls with the same direction in at least two of the four datasets (rows, ordered by the number of the four datasets that call them), in the seven additional datasets (left block) and the four datasets (right block). Each column is labeled with the dataset’s publication year and then its number of donors analyzed, and the seven additional datasets are in the order of Supplementary Table S2. Cell colors mark the status: red for a DEG with higher expression in AD, blue for a DEG with lower expression in AD, grey for a gene that entered the Benjamini-Hochberg procedure but was not called, and white for a gene that did not enter it. The number in a called cell is the gene’s rank by calibrated p-value among the dataset’s genes that entered the procedure. A dagger marks Mathys 2024, 46 of whose 48 donors are in Sun; one of the 48 had fewer than 20 microglia and is not analyzed, which leaves the 47 of its label.

**Table S1.** The four datasets used for nomination and calibration. Donors and nuclei are counted after quality control, and a donor is classified as AD by a CERAD score of moderate or frequent. Sequencing depth is the median number of unique molecular identifiers (UMIs) per nucleus and the median number of genes detected per nucleus, both computed over the 5,256 tested genes.

| Dataset | Donors (AD) | Microglial nuclei | UMIs per nucleus | Genes per nucleus | States annotated by the authors |
|---|---|---|---|---|---|
| Prater (2023)<sup>4</sup> | 22 (12) | 127,367 | 1,399 | 792 | 10 clusters |
| Gabitto (2024)<sup>6</sup> | 80 (53) | 41,187 | 3,142 | 1,476 | 6 supertypes |
| Sun (2023)<sup>3</sup> | 340 (204) | 64,860 | 1,849 | 1,007 | 12 states |
| Green (2024)<sup>5</sup> | 428 (276) | 81,625 | 1,976 | 1,162 | 16 subpopulations |

**Table S2.** The seven additional datasets and the three brainSCOPE datasets of the aging analysis. Donors and nuclei are those analyzed: donors with a CERAD-based status, every covariate of the design, and at least 20 microglia in the additional datasets, and control donors with at least 20 microglia in brainSCOPE. Sequencing depth is the median number of unique molecular identifiers (UMIs) per nucleus and the median number of genes detected per nucleus. In Gazestani, the status is the amyloid-*β* load of the biopsy and the counts are corrected for ambient RNA, and Lee sequenced sorted whole cells and not nuclei. CMC, CommonMind Consortium; SZBD, schizophrenia and bipolar disorder.

| Dataset | Donors (AD) | Microglial nuclei | UMIs per nucleus | Genes per nucleus |
|---|---|---|---|---|
| *Additional datasets* |  |  |  |  |
| Mathys (2019)<sup>2</sup> | 34 (18) | 1,723 | 420 | 341 |
| Lau (2020)<sup>22</sup> | 19 (10) | 7,559 | 1,055 | 703 |
| Zhou (2020)<sup>23</sup> | 19 (9) | 2,173 | 630 | 471 |
| Morabito (2021)<sup>24</sup> | 13 (11) | 3,053 | 2,437 | 1,104 |
| Gazestani (2023)<sup>25</sup> | 51 (13) | 57,612 | 2,657 | 1,318 |
| Mathys (2024)<sup>26</sup> | 47 (25) | 9,262 | 1,724 | 974 |
| Lee (2026)<sup>27</sup> | 90 (49) | 324,757 | 2,540 | 1,124 |
| *brainSCOPE (2024)<sup>31</sup>, control donors only* |  |  |  |  |
| CMC | 28 (0) | 2,051 | 621 | 454 |
| SZBDMulti-Seq | 21 (0) | 2,835 | 1,358 | 816 |
| Girgenti-multiome | 17 (0) | 10,624 | 935 | 579 |

## Notes

### Competing Interest Statement

The authors have declared no competing interest.

